# Association of AdeIJK inactivation with phenotypic heterogeneity and stress adaptation in *Acinetobacter baumannii*

**DOI:** 10.64898/2026.12.17.775027

**Authors:** Yingqi Jin, Wuen Ee Foong, Yue Chen, Jer Ping Ooi, Jiabin Huang, Heng-Keat Tam

## Abstract

**Background:** The emergence of tigecycline-resistant *Acinetobacter baumannii* poses a major challenge to antimicrobial therapy. However, how subinhibitory antibiotic exposure influences antimicrobial tolerance and population heterogeneity in *A. baumannii* remains poorly understood. This study investigated the effects of low-dose tigecycline exposure on the wildtype ATCC19606 strain and its isogenic efflux pump knockout mutants.

**Results:** Tigecycline exposure revealed distinct growth phenotypes within the Δ*adeIJ* population, from which two morphologically distinct subpopulations were isolated, opaque, MacConkey-positive (AdeIJ^MP^) and translucent, MacConkey-negative (AdeIJ^MN^) variants. Both variants exhibited increased tolerance to tigecycline and tetracycline relative to the parental Δ*adeIJ* strain, whereas AdeIJ^MP^ showed enhanced tolerance to meropenem and doripenem. In contrast, AdeIJ^MN^ displayed impaired growth under host-mimicking conditions, increased biofilm formation, and markedly attenuated virulence in the *G. mellonella* infection model. Whole-genome sequencing identified an IS*Aba*11 insertion in the putative *gne1* gene in AdeIJ^MN^, potentially affecting surface polysaccharide biosynthesis.

**Conclusion:** Inactivation of *adeIJ* is associated with the emergence of distinct phenotypic subpopulations exhibiting contrasting antimicrobial tolerance, host-associated growth, biofilm formation, and virulence. These findings highlight a broader role for the AdeIJK efflux pump in shaping population heterogeneity and bacterial adaptation, providing insight into how antibiotic exposure and efflux pump disruption may influence the physiological diversity of *A. baumannii* populations.

## Introduction

Antibiotic resistance poses a persistent threat to global health, exacerbated by the dwindling pipeline of novel antimicrobials and the widespread misuse of existing agents in both clinical and agricultural settings. The escalating prevalence of multidrug-resistant Gram-negative bacteria has been particularly alarming, further intensified by the overuse and inappropriate prescription of antibiotics. For decades, it was widely assumed that clinically relevant antimicrobial resistance primarily arises through exposure to high antibiotic concentrations in environment [1 Benveniste 1973]. However, accumulating evidence indicates that sublethal antibiotic concentrations can also drive bacterial adaptation by inducing global transcriptional and metabolic reprogramming [2 Gullberg 2011, 3 Wistrand-Yuen 2018]. Such physiological responses may enable initially susceptible populations to tolerate antibiotic stress, thereby promoting the emergence and eventual fixation of resistance determinants. In parallel, increasing attention has been directed toward antibiotic heteroresistance, a phenomenon in which genetically similar bacterial populations contain subpopulations with substantially higher levels of resistance than the dominant population [4 Balaban 2019]. Several mechanisms have been proposed to explain this population structure. Heteroresistance often arises from transient gene amplifications of resistance determinants, which are genetically unstable and can rapidly revert to the original susceptible genotypes once selective pressure is removed [5 Nicoloff 2019]. Alternatively, heteroresistance can also arise through genetic mutations, including point mutations, insertion sequence insertions, or small deletions that confer resistance [6 Jo 2021]. When these mutations impose little or no fitness cost, they can persist even in the absence of antibiotics, leading to stable heteroresistance. In contrast, resistance mutations associated with a substantial fitness cost may revert once antibiotic pressure is removed. Compensatory second-site mutations can further shape these dynamics by restoring fitness while reducing resistance, resulting in mixed populations of rare resistant cells and a dominant susceptible population.

Tigecycline, a glycylcycline antibiotic used as a last-resort treatment for infections caused by multidrug-resistant Gram-negative pathogens, is increasingly compromised by emerging resistance [7 Anthony 2008, 8 Wareth 2020]. This is of particular concern in *Acinetobacter baumannii*, an opportunistic pathogen associated with difficult-to-treat infections. Tigecycline resistance in *A. baumannii* has frequently been linked to upregulation of the Resistance-Nodulation-Division (RND) efflux pump AdeB [9 Hornsey 2010, 10 Peleg 2007]. However, *adeABC* expression does not always correlate with tigecycline MICs in clinical isolates, implying that additional mechanisms contribute to resistance [11 Yoon 2013]. Indeed, subinhibitory tigecycline exposure can induce adaptive tolerance through upregulation of TetA and the RND efflux system AdeFGH [12 Foong 2020], while heteroresistance has also been implicated in the emergence of reduced susceptibility within initially susceptible populations [6 Jo 2021]. Together, these findings highlight the multifactorial nature of tigecycline adaptation in *A. baumannii*.

RND transporters contribute to intrinsic antimicrobial resistance in Gram-negative bacteria, and play broader roles in cell-to-cell communication, redox homeostasis, signaling molecule transport, and membrane and lipid homeostasis [13 Jiang 2019, 14 Leus 2020, 15 Foong 2026]. In *A. baumannii*, AdeABC and AdeIJK share overlapping substrate profiles, including tigecycline, but differ in their evolutionary distributions. *adeIJK* is widely conserved across *Acinetobacter*, whereas *adeABC* is more variably distributed [10 Peleg 2007, 16 Damier-Piolle 2008, 17 Darby 2023, 18 Naidu 2023). Beyond drug efflux, disruption of these RND systems affects motility, competence, biofilm formation, iron acquisition, lipid and carbon metabolism, and efflux networks [14 Leus 2020]. Our previous transcriptomic studies further revealed distinct responses to *adeAB* and *adeIJ* inactivation, involving ribosomal function, iron-sulfur cluster biogenesis, propanoate metabolism, phenylacetate catabolism and ABC transporters. Moreover, elevated basal and H_2_O_2_-induced reactive oxygen species (ROS) levels and increased sensitivity to nitrosative stress and Cu^2+^ in a Δ*adeIJ* strain suggest a role for AdeIJK in oxidative and metal stress responses [15 Foong 2026]. However, how RND transporters influence bacterial adaptation during antibiotic stress remains poorly understood. Here, we investigated the effects of *adeAB* or *adeIJ* inactivation during tigecycline exposure in *A. baumannii* ATCC19606. Our findings identify AdeIJK as a contributor to phenotypic heterogeneity under antibiotic selection, extending its role beyond antimicrobial resistance and stress homeostasis.

## Materials and methods

### Bacterial strains and growth conditions

All the *A. baumannii* strains were maintained at −80°C in 20% glycerol (Table S1). *A. baumannii* strains were cultured in sterile LB media. To confirm the phenotypes of AdeIJ^MN^ and AdeIJ^MP^ strains, their growth on LB and MacConkey agar was assessed before proceeding with subsequent experiments.

### Markerless gene knockout using pBIISK_sacB/kanR

Markerless gene knockout mutants of *A. baumannii* ATCC19606 (Δ*adeAB*, Δ*adeRS*, Δ*adeRSAB*, and Δ*adeIJ*) were performed as previously described [19 Foong 2019] and all primers used are listed in Table S2. Briefly, 1500 bp upstream and downstream of the targeted gene were amplified by PCR. The resulting PCR products were cloned into pBIISK_sacB/kanR by Gibson assembly. The plasmid pBIISK_sacB_cloned-fragments was electroporated into *A. baumannii* cells (The MicroPulser System program Ec1). Transformants were selected on LB agar + 50 mg/L kanamycin and counter-selection was performed on LB + 15% sucrose. Gene knockout mutants were verified by PCR and sequencing.

### Growth kinetics under tigecycline exposure

The experimental design for no, single, and repeated tigecycline exposure regimens is illustrated in Fig 1A. Overnight cultures of wildtype *A. baumannii* ATCC19606, Δ*adeAB*, and Δ*adeIJ* strains were inoculated into 7 mL of fresh LB broth, with or without 0.5 µg/mL tigecycline, to an initial OD_600_ of 0.006 and incubated for 18 h. These cultures were subcultured into 100 ml of fresh LB broth, with or without 0.5 µg/mL tigecycline, at an initial OD_600_ of 0.004 and incubated at 37°C with shaking at 180 rpm for a further 24 h. Growth was monitored by measuring OD_600_ at hourly intervals. Following repeated tigecycline exposure, plating of the Δ*adeIJ* culture onto LB agar revealed two distinct colony morphotypes. These phenotypic variants were subsequently isolated and purified by subculturing before being preserved as glycerol stocks for further characterization.

**Fig 1.**
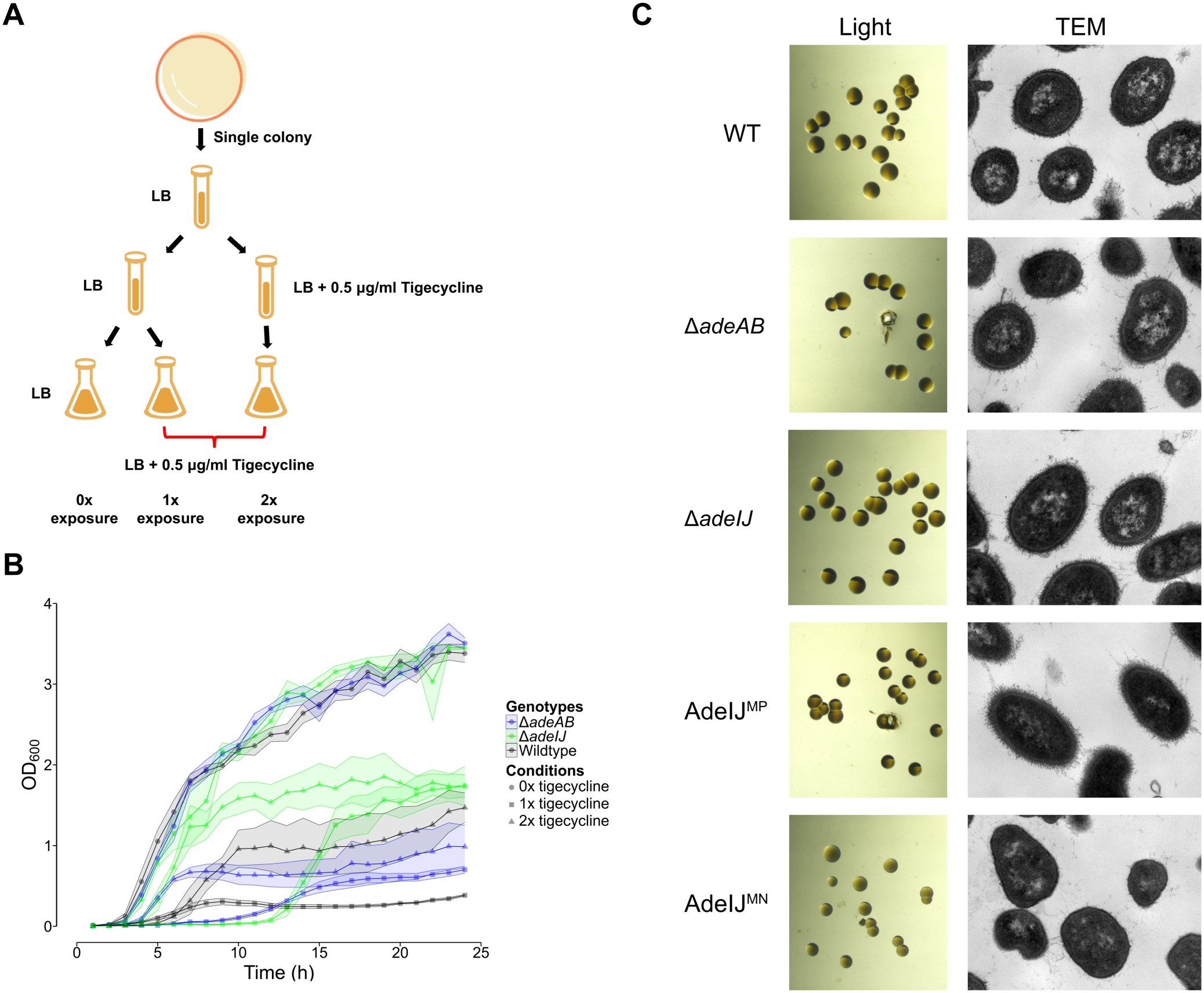
Growth kinetics and colony morphology of wildtype and RND efflux pump knockout strains of *A. baumannii* under tigecycline stress. (A) Schematic representation of the no, single, and repeated tigecycline exposure regimes. (B) Growth kinetics following the respective exposure regimens. Data represent means ± SEM from at least three independent biological replicates. (C) Left: opaque and translucent colony morphotypes of AdeIJ variants, visualized under transmitted light beneath the agar surface. Right: Representative transmission electron microscopy (TEM) images of each strain are shown.

### Morphology examination via light microscopy and transmission electron microscopy

Overnight bacterial cultures were adjusted to an OD_600_ of 1.0 and serially diluted tenfold. Aliquots (4 μL) of the appropriate dilutions were spotted on LB agar plates and incubated at 37 °C for 18 h. Colony morphology was subsequently examined by light microscopy, with transmitted light directed from beneath the agar surface. For transmission electron microscopy (TEM) [20 Chin 2018], overnight bacterial cultures were centrifuged for 10 min at 4°C. The supernatant was discarded, and the cell pellets were resuspended in electron microscopy fixative solution (BIOSSCI Biotechnology Co Ltd, China). The fixed samples were washed and dehydrated through an ethanol series, infiltrated with SPI-PON 812 resin (SPI Supplies, USA), and incubated at 37°C overnight. The resin-embedded samples were polymerized at 60°C for 48 h and sectioned into 60–80-nm-thick ultrathin sections using an EM UC7 ultramicrotome (Leica Biosystems, Germany). Sections were stained with 2% uranyl acetate and 2% lead citrate, and examined using a HT7800 transmission electron microscope (Hitachi, Japan).

### Whole genome sequencing

Genomic DNA was extracted using the standard phenol-chloroform method [21 Wright 2017], sheared to an average fragment size of ∼350 bp using a Covaris LE220R-plus system (Covaris, USA), and used for library preparation with the Rapid Plus DNA Lib Prep kit (ABclonal Technology, China). Paired-end sequencing (2 x 150 bp) was performed on an Illumina NovaSeq platform by Novogene (Beijing, China), while long-read sequencing of the same isolates was performed using the PromethION platform (Oxford Nanopore Technologies, ONT). Raw Illumina reads were quality-filtered using Trimmomatic v0.39 [22 Bolger 2014]. Hybrid genome assemblies were generated using Unicycler v0.5.1 [23 Wick 2017], by combining Illumina short reads and ONT long reads, yielding complete, circularized replicons. The assemblies of the wildtype, Δ*adeAB*, and Δ*adeIJ* strains each comprised one chromosome and two plasmids (3 contigs each), whereas AdeIJ^MP^ and AdeIJ^MN^ each comprised one chromosome and a single fused p1/p2 plasmid (2 contigs). Single-nucleotide polymorphisms (SNPs) and small insertions and deletions (InDels) were identified relative to the *A. baumannii* ATCC19606 reference geneome (GenBank accession no. CP059040) using Snippy v4.6.0 [24 Seeman 2015] and SPANDx v4.1 [25 Sarovich 2014]. Variants were functionally annotated using SnpEff v5.1 [26 Cingolani 2012], and only variants concordantly identified by both pipelines were retained. Structural variants, including the *adeIJ* deletion, tRNA-Gln tandem contraction and IS*Aba*11 insertion, were identified by aligning the assemblies to the reference using nucmer (MUMmer4) [27 Marçais 2018], following by variant calling with Assemblytics v1.2.1 [28 Nattestad 2020].

### Drug agar plate dilution assay

Drug susceptibility assays were performed as previously described [12 Foong 2020] with minor modifications. Briefly, overnight cell cultures of wildtype and RND efflux pump knockout strains of *A. baumannii* ATCC19606 were adjusted to an OD_600_ of 1.0 and serially diluted tenfold (10^-1^-10^-6^). Aliquots (4 μL) of each dilution were spotted onto LB agar plates supplemented with the indicated compounds at the concentrations specified in Fig. 2. Plates were incubated at 37°C for 16-24 h, after which bacterial growth was assessed.

**Fig 2.**
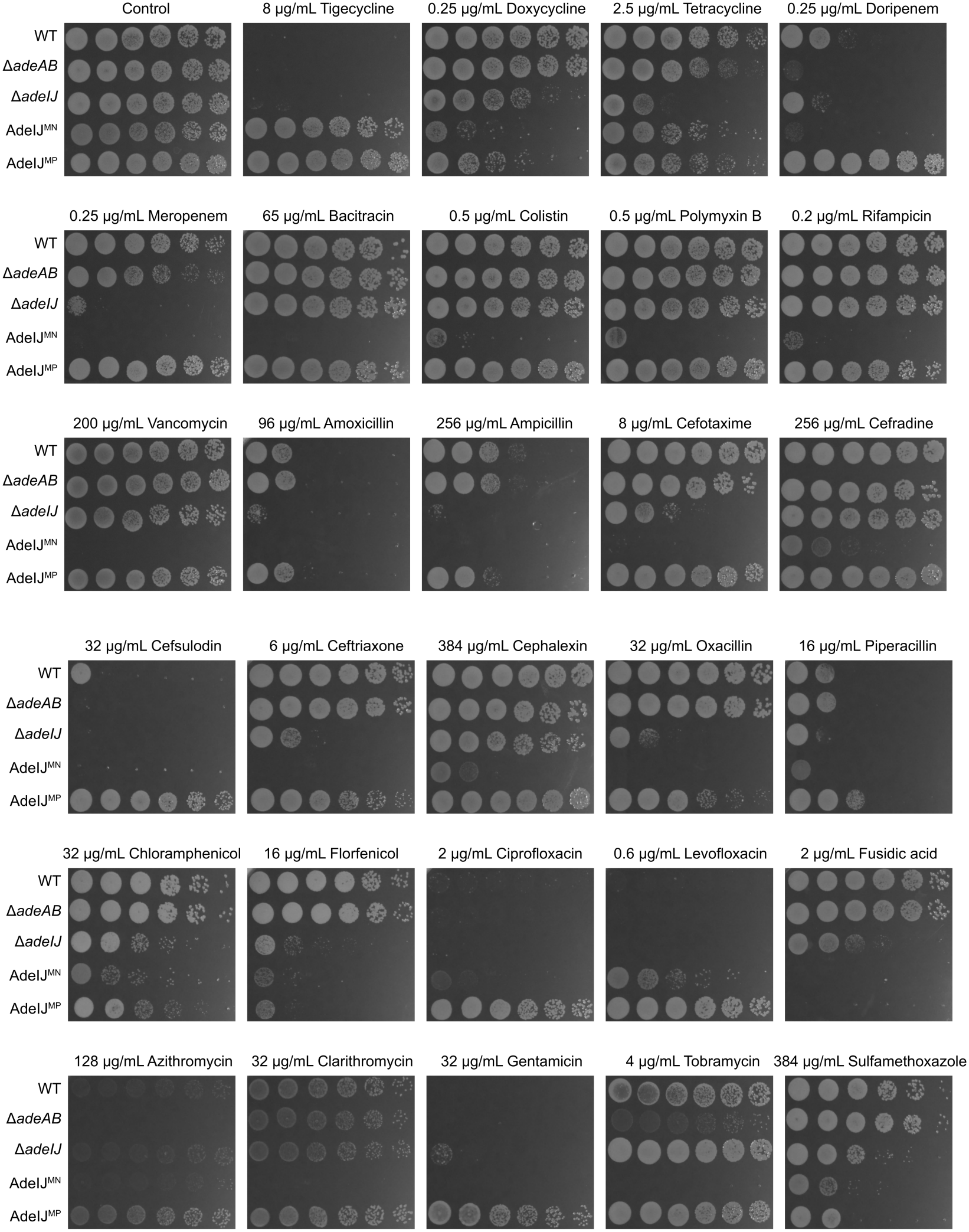
Antibiotic susceptibility profiles of *A. baumannii* strains and subpopulations assessed by serial dilution spot assays. Serially Diluted bacterial cultures (10^-1^–10^-6^, from left to right) were spotted onto LB agar supplemented with the indicated antibiotics at the concentrations specified above each plate. Experiments were performed at least three times, and representative results are shown.

### Biofilm formation assay

Biofilm formation assay was performed as previously described [29 Foong 2025]. Overnight cultures of *A. baumannii* strains were diluted in fresh LB medium to an OD_600_ of 0.02. For each strain, 30 μL of the diluted culture was inoculated into 120 μL LB medium with or without 0.25 μg/mL tigecycline in a polystyrene U-bottom 96-well plate and incubated statically at 37°C for 24 h. Bacterial growth was measured at OD_600_. After incubation, the culture supernatant was discarded and the wells were gently washed three times with distilled water to remove planktonic cells. The remaining biofilm cells were stained with 150 μL of 0.1% (w/v) crystal violet for 20 min at room temperature. The staining solution was removed and the wells were rinsed three times with distilled water. The stained biofilms were then solubilized with absolute ethanol, and the absorbance was measured at OD_600_. Biofilm formation was expressed as the OD_600_/OD_600_ ratio to normalize biofilm biomass to total bacterial growth.

### Swarming Assays

Swarming motility assays were determined as previously described [29 Foong 2025]. Overnight cultures were diluted to OD_600_ of 0.1, and a 4 µL drop was pipetted onto an LB medium consisting of 0.4% agar. The agar plates were incubated at 37°C for 24 h. Statistical comparisons were performed using a linear mixed effects model fitted by restricted maximum likelihood (REML) with a random intercept structure. The model was defined as “Diameter ∼ 0 + Genotype + (1 | Experiment)” and implemented using the “lme4” package in R 4.4.1 [30. Bates 2015]. Pairwise comparisons between genotypes were conducted using general linear hypothesis testing with Tukey’s multiple comparison correction in the “multcomp” package [31. Hothorn 2008].

### Growth curve analysis under MacConkey and host-mimicking conditions

Growth curve analysis was performed as previously described [32 Tam 2020], with minor modifications. Briefly, overnight cultures of *A. baumannii* strains were diluted in fresh LB broth to an OD_600_ of 0.02. Aliquots (30 μL) of the diluted cultures were inoculated into 120 μL of LB broth (control), MacConkey broth, Dulbecco’s modified Eagle’s medium (DMEM, Thermo Fisher Scientific, USA), Roswell Park Memorial Institute (RPMI) 1640 media (Thermo Fisher Scientific, USA), or LB broth supplemented with 50% adult bovine serum (ABS, Bio-Channel Biotechnology Co., Ltd., China) in liquid medium in a U-bottom 96-well polystyrene plate. Cultures were incubated at 37°C for 23 h with agitation (2-mm linear amplitude) and OD_600_ was measured at 18 min intervals using a Tecan Infinite M200 Pro Microplate Reader (Tecan, Switzerland). Bacterial growth curves were individually processed and analyzed using the “gcplyr” package [33 Blazanin 2024]. Growth parameters, including maximum growth rates (μ_max_), lag time, time to reach μmax (*T*_μmax_, h), and the maximum OD_600_ (OD_max_), were compared between the wildtype and Δ*adeIJ* morphotypes using analysis of variance (ANOVA) followed by Dunnett’s multiple comparison post-hoc test in R 4.4.1.

### Galleria mellonella killing assay

The *Galleria mellonella* (Tianjin Huiyude Biotech Company, China) killing assay was performed as previously described [34 Peleg 2009]. Final-instar larvae (approximately 300 mg each) were used as infection models. Approximately 10 randomly selected caterpillars were included per experimental group, with four independent biological replicates. Overnight bacterial cultures were harvested by centrifugation at 8000 rpm for 10 min, washed twice, and resuspended in sterile phosphate-buffered saline (PBS; 8 g/L NaCl, 0.2 g/L KCl, 0.25 g/L KH_2_PO_4_, and 1.44 g/L Na_2_HPO_4_). The bacterial suspensions were adjusted to 10^8^ CFU/mL. Approximately 10 μL of the bacterial suspension was injected into the hemocoel of each larva through the last left proleg using a Hamilton 750RN syringe fitted with a PB600-1 repeating dispenser. Infected larvae were incubated at 37°C and monitored daily for 3 days. Survival was analyzed using the Kaplan-Meier method to estimate survival probabilities over time for each morphotype group and the PBS-injected control. Statistical analyses were performed in R 4.4.1 using the “survival” and “survminer” packages [35 Therneau 2000].

### RNA extraction and quantitative reverse transcription PCR (RT-qPCR)

Cell growth for RNA extraction was performed as previously described [36 Foong 2025]. Briefly, overnight cultures of *A. baumannii* ATCC19606 and the AdeIJ-derived subpopulations were inoculated into 25 mL of LB broth to an initial OD_600_ of 0.05. Cultures were incubated at 37°C with shaking at 180 rpm until they reached an OD_600_ of 0.6–0.8. Harvested cultures were treated with RNAstore Reagent (Tiangen Biotech Co. Ltd., China) and the total RNA was extracted using RNAprep Pure Bacteria Kit (Tiangen Biotech Co. Ltd., China).

Reverse transcription was performed using the FastSensi gDNA dispelling RT SuperMix (Tiangen Biotech Co. Ltd., China) with 500 ng of total RNA as template. Quantitative PCR (qPCR) was performed on a Bio-Rad CFX Connect (Bio-Rad Laboratories, USA) thermal cycler using 2× Universal SYBR Green Fast qPCR Mix (AbClonal Technology, China) with 400 ng of total cDNA per reaction. The primers used are listed in Table S2, and *rpoB* was used as the reference gene. ΔC_T_ values were calculated as C_T_(*rpoB*) – C_T_(target gene), as previously described [12 Foong 2020]. ΔΔC_T_ values represent the mean difference in ΔC_T_ between the indicated strains or populations. For statistical analysis, ΔC_T_ values were analyzed in R 4.4.1 using a factorial linear model (ΔC_T_ ∼ Gene * Strain) to assess the effects of Gene, Strain, and their interaction [37 Wilkinson 1973]. Estimated marginal means for Strains within each Gene and Tukey-adjusted pairwise comparisons were calculated using the “emmeans” package.

### *N*-phenyl-1-naphthylamine (NPN) uptake assay

NPN uptake experiments were performed as described previously [38 Westfall 2017], with minor modifications. Briefly, overnight bacterial cultures were inoculated into 25 mL of fresh LB broth to an OD_600_ of 0.08 and incubated at 37°C with shaking at 180 rpm until an OD_600_ of 1.0 was reached. Cells were harvested by centrifugation, washed twice with HMG buffer (50 mM HEPES-KOH pH7.0, 1 mM MgSO_4_, 0.4 mM glucose), and resuspended in the same buffer to an OD_600_ of 1.0. For each measurement, 75 μL of bacterial suspension was mixed with 75 μL of HMG buffer containing 40 μM NPN. Fluorescence was monitored for 200 s using a Tecan Microplate Reader (Tecan, Switzerland), with excitation and emission wavelengths set to 350 and 405 nm, respectively. NPN fluorescence curves were fitted by non-linear least squares regression with the Levenberg-Marquardt algorithm using multiple starting values, as implemented in the “nls.multstart” package in R 4.4.1 [39 Padfield 2021]. Data were fitted to a simple-exponential association model, *F* ∼ *A_1_* + *A_2_* [(1 – exp(-*k*t)], where *A_1_* represents the initial fluorescence, *A_2_* represents the amplitude of the fluorescence, *k* is the rate constant, and *t* is time [38 Westfall 2017].

## Results

### Tigecycline susceptibility profiles of *A. baumannii* ATCC19606 RND knockout strains

A previous study demonstrated that *A. baumannii* develops adaptive tolerance to tigecycline upon exposure to subinhibitory concentrations, underscoring the critical role of RND transporters in tigecycline efflux [12 Foong 2020]. To elucidate the molecular basis of this adaptation, we constructed deletion mutants of *adeAB*, *adeSR*, *adeSRAB*, and *adeIJ* in *A. baumannii* ATCC19606 and evaluated their tigecycline susceptibilities on LB agar. Notably, the ATCC19606 genome lacks the *adeC* gene [40 Nemec 2007], and deletion of *adeK* in this strain disrupts the function of the AdeAB efflux pump due to the complementary role of AdeK in assembling the AdeAB-AdeK tripartite complex [41 Sugawara 2014]. Therefore, we focused on the *adeIJ* knockout mutant rather than *adeIJK* deletions.

Consistent with prior findings [12 Foong 2020], inactivation of *adeAB* markedly increased tigecycline susceptibility, whereas Δ*adeIJ* mutants retained partial resistance relative to Δ*adeAB* (Fig S1). The Δ*adeSRAB* strain, which also lacks the two-component regulator *adeSR*, exhibited a tigecycline susceptibility profile indistinguishable from that of the Δ*adeAB* strain, while loss of *adeSR* alone similarly sensitized cells to tigecycline (Fig S1). These findings indicate that both AdeAB and AdeIJK contribute to intrinsic tigecycline resistance. We next investigated whether sub-MIC tigecycline exposure could induce adaptive changes in susceptibility among the RND-deficient strains. MIC testing revealed slightly reduced tolerance to tigecycline in Δ*adeAB* compared to the wildtype strain (Table 1). However, following pre-exposure to sub-MIC tigecycline (0.5 μg/mL) for 16–18 h, all strains, including RND-deficient mutants, exhibited tigecycline susceptibility profiles comparable to that of the wildtype strain (Fig S1 and Table 1). This observation suggests that prior tigecycline exposure can promote adaptive tolerance through mechanisms that are not strictly dependent on the major RND efflux pumps. Given previous reports that tigecycline exposure can alter susceptibility to antibiotics targeting the outer membrane and peptidoglycan in Gram-negative bacteria [42 Albur 2012, 43 Cikman 2015, 44 Haeili 2022], we further examined susceptibility to polymyxin B and carbapenems. Notably, sub-MIC tigecycline pre-exposure substantially increased susceptibility to polymyxin B but decreased susceptibility to carbapenems across all tested strains, including the RND-deficient mutants (Fig S1). Collectively, these findings suggest that sub-MIC tigecycline exposure induces RND-independent adaptive responses that enhance tolerance to tigecycline and carbapenems while concurrently increasing collateral susceptibility to polymyxin B.

**Table 1.**
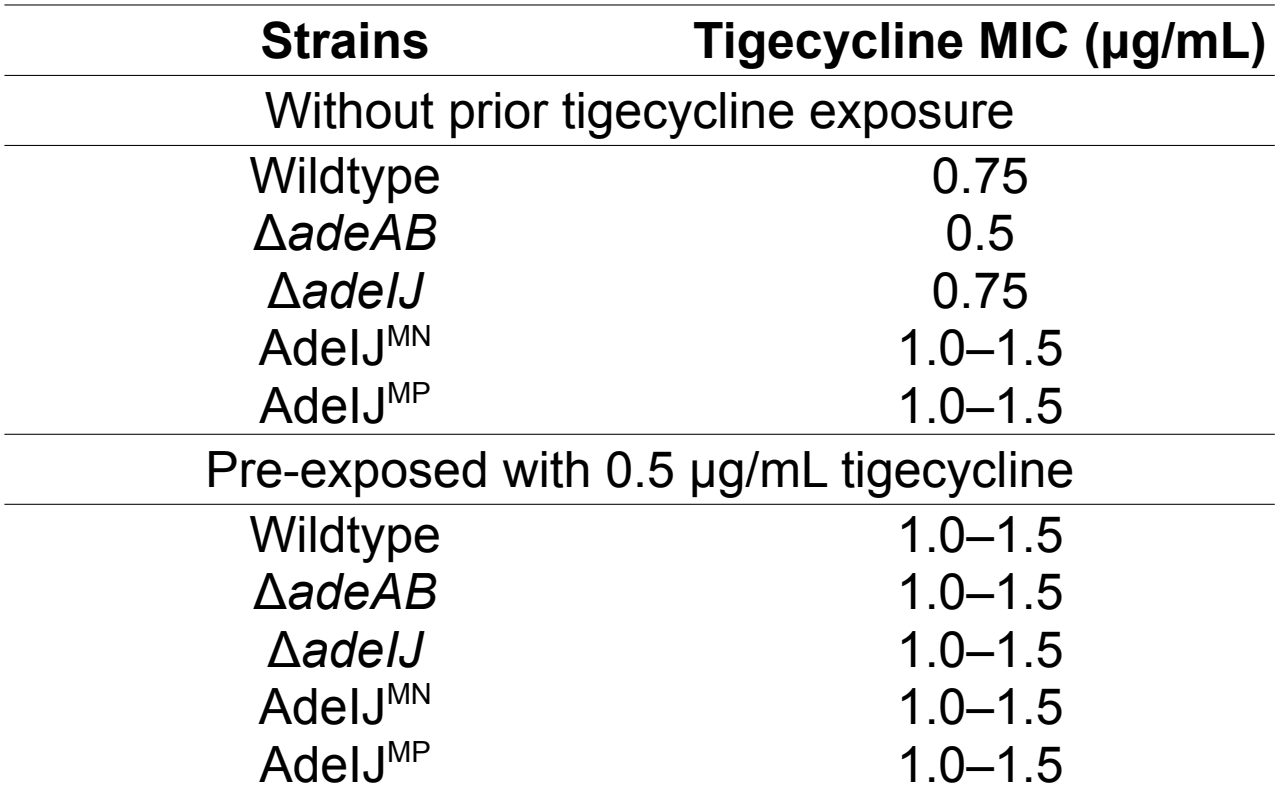
Tigecycline MIC of wildtype *A. baumannii* ATCC19606 and Δ*adeIJ* morphotypes.

| **Strains** | **Tigecycline MIC (µg/mL)** |
|---|---|
| Without prior tigecycline exposure |  |
| Wildtype | 0.75 |
| Δ*adeAB* | 0.5 |
| Δ*adeIJ* | 0.75 |
| AdeIJ<sup>MN</sup> | 1.0–1.5 |
| AdeIJ<sup>MP</sup> | 1.0–1.5 |
| Pre-exposed with 0.5 µg/mL tigecycline |  |
| Wildtype | 1.0–1.5 |
| Δ*adeAB* | 1.0–1.5 |
| Δ*adeIJ* | 1.0–1.5 |
| AdeIJ<sup>MN</sup> | 1.0–1.5 |
| AdeIJ<sup>MP</sup> | 1.0–1.5 |

### Growth of RND mutants in the presence of tigecycline

Given that sub-MIC tigecycline exposure promoted adaptive tolerance in RND mutants on tigecycline-supplemented LB agar, we examined the growth dynamics of WT, Δ*adeAB*, and Δ*adeIJ* in LB broth with or without single or repeated tigecycline exposure (Fig 1A). As expected, RND inactivation did not impair growth in antibiotic-free LB (Fig 1B). However, addition of 0.5 μg/mL tigecycline markedly inhibited both Δ*adeAB* and wildtype, whereas Δ*adeIJ* exhibited substantially improved growth under the same conditions (Fig 1B). Notably, Δ*adeAB* and wildtype displayed a diauxic growth pattern upon tigecycline exposure, while Δ*adeIJ* did not (Fig. 1B). This observation suggests that Δ*adeAB* and wildtype undergo an adaptive tigecycline tolerance phase, while loss of *adeIJ* abolishes this adaptive transition yet enhances overall tigecycline tolerance. Consistent with the agar-based observations, prior tigecycline exposure enhanced tolerance across strains, with Δ*adeIJ* consistently outperforming both Δ*adeAB* and wildtype.

### Isolation of phenotypically distinct subpopulations

During agar-based tigecycline susceptibility assays, we adventitiously observed two morphologically distinct colony types when tigecycline-exposed Δ*adeIJ* cells were plated on LB agar (Fig 1C). One resembled the parental Δ*adeIJ* morphotype, whereas the other exhibited increased transparency when viewed under transmitted light from beneath the agar surface. These observations suggested the emergence of phenotypically heterogenous subpopulations in the Δ*adeIJ* background following tigecycline exposure. Neither the wildtype nor Δ*adeAB* strains displayed comparable colony variation under the same conditions, distinguishing this phenotype from the phase-variable colony morphotypes previously described in *A. baumannii* AB5075 [45 Tipton 2015]. To facilitate further characterization, we designated the opaque and transparent subpopulations AdeIJ^MP^ and AdeIJ^MN^, respectively (discussed later). Transmission electron microscopy (TEM) further revealed that the AdeIJ^MN^ cells had reduced or undetectable pilus-like structures, whereas AdeIJ^MP^, parental Δ*adeIJ*, and Δ*adeAB* exhibited cell morphology comparable to that of the wildtype strain (Fig 1C).

### Differential MacConkey susceptibility of AdeIJ-derived subpopulations

To further characterize the two morphologically distinct subpopulations, we assessed their ability to grow on MacConkey agar, which contains bile salts and crystal violet that inhibit the growth of susceptible bacteria [46 Adams 1967, 47 Begley 2005]. Given the reported roles of AdeIJK in membrane maintenance and lipid transport [13 Jiang 2019, 14 Leus 2020], we hypothesized that *adeIJ* disruption might alter outer membrane properties and compromise growth under MacConkey-associated stress. Accordingly, the isolated subpopulations were streaked onto MacConkey agar and incubated at 37°C overnight. The wildtype, Δ*adeAB*, and parental Δ*adeIJ* strains grew readily on MacConkey agar, with growth comparable to that on LB agar (Fig 3A). In contrast, the two Δ*adeIJ*-derived subpopulations displayed distinct growth phenotypes. The opaque subpopulation retained the ability to grow on MacConkey agar and was designated AdeIJ^MP^ (MacConkey-positive), whereas the translucent subpopulation showed impaired growth and was designated AdeIJ^MN^ (MacConkey-negative) (Fig 3A). Consistent with this phenotype, AdeIJ^MN^ failed to grow in MacConkey broth, although its growth in LB broth was comparable to that of the other strains (Fig 3B). We further compared the growth kinetics of these strains in MacConkey broth. Despite their comparable growth on MacConkey agar, the parental Δ*adeIJ* and AdeIJ^MP^ strains exhibited significantly prolonged lag phases and reduced maximum cell densities (OD_max_), maximum growth rates (μₘₐₓ), and time to reach μₘₐₓ (*T*_μmax_) relative to the wildtype strain (Fig S2). Notably, AdeIJ^MP^ exhibited improved growth kinetics compared with the parental Δ*adeIJ* strain for most parameters, although its μₘₐₓ was significantly lower (Fig S2). The Δ*adeAB* strain also reached a higher OD_max_ than the wildtype strain (Fig S2D), although the basis for this difference remains unclear. To assess the stability of these phenotypes, both subpopulations were passaged on LB agar before being retested on MacConkey agar. Their differential growth phenotypes persisted following passage, supporting the stability of the AdeIJ^MP^ and AdeIJ^MN^ phenotypes under the conditions tested. Collectively, these findings demonstrate that the Δ*adeIJ*-derived subpopulations exhibit distinct growth phenotypes, particularly under MacConkey-associated stress, relative to their parental strain.

**Fig 3.**
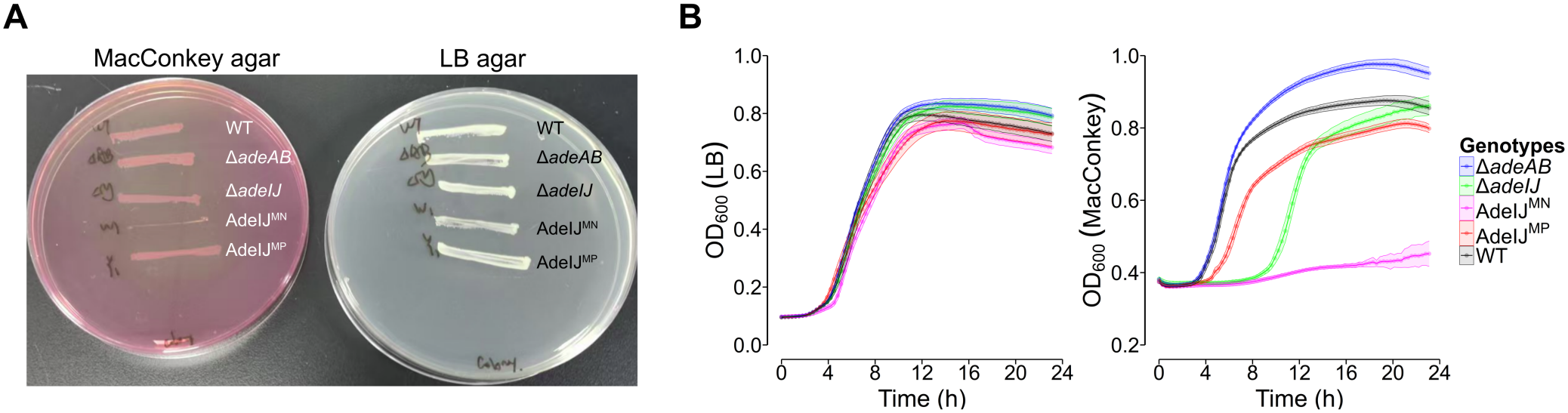
Differential growth of *A. baumannii* strains under LB and MacConkey media. (A) Colony growth of *A. baumannii* strains on LB and MacConkey agar. (B) Growth kinetics in LB and MacConkey broth. Data represent means with corresponding 95% confidence interval from at least four independent biological replicates.

### Genomic analysis reveals IS*Aba*11 insertion in H0N29_18290 in the AdeIJ^MN^ subpopulation

To investigate whether genetic variation underlies the observed phenotypic heterogeneity, we performed whole-genome sequencing (WGS) of AdeIJ^MP^ and AdeIJ^MN^ (Table S3, Fig S3). As expected, comparative genome analysis revealed a conserved 4,443-bp deletion across all *adeIJ* knockout isolates (CP059040:737224–741667, reverse strand), resulting in the complete loss of *adeI* and *adeJ* and a modification of *adeK* (Fig S3A). Specifically, approximately 9-bp at the 5’-end of *adeK* were replaced by a 6-bp sequence derived from the 5’-end of *adeI*, together with a BamHI recognition site (GGATCC). Although this rearrangement preserves the *adeK* open reading frame, it alters the N-terminal amino acid sequence (MQK to MMGS) and is predicted to compromise the functional integrity of the AdeIJK efflux system.

In addition to this shared genomic background, a 1,101-bp IS*Aba11* insertion was identified within the H0N29_18290 coding region in AdeIJ^MN^ isolate (CP059040:3853883–3853888, reverse strand; Fig S3B). The insertion was flanked by a 5-bp target-site duplication and showed 100% sequence identity to IS*Aba*11 (GenBank: JF309050.1). H0N29_18290 was initially annotated as encoding a putative UDP-glucose 4-epimerase in the ATCC19606 genome. Given the involvement of UDP-glucose 4-epimerases in surface polysaccharide biosynthesis [48 Pierson 1996, 49 Kenyon 2013], we performed *in silico* capsular locus typing and found that H0N29_18290 is located within the KL3 locus (spanning H0N29_18285– H0N29_18380; Fig S4), suggesting a potential role in capsular polysaccharide (CPS) biosynthesis [50 Cahill 2022]. The gene was subsequently designated *gne1* and annotated as encoding a putative UDP-glucose/UDP-*N*-acetyl-glucosamine 4-epimerase. Its disruption by IS*Aba*11 insertion may alter the composition or structure of surface polysaccharides, potentially affecting capsule properties and antibiotic susceptibility [51 Klimkaite 2026]. Additionally, a single nucleotide polymorphism was identified upstream of H0N29_09480, encoding an unknown protein (Table S3). Finally, AdeIJ^MN^ and AdeIJ^MP^ isolates shares a 121-bp tandem contraction at the tRNA-Gln locus (CP059040:3124916–3125037; Fig S3C), reducing the repeat copy number from four to three. Although this contraction is unlikely to have a direct phenotypic effect, it may serve as a lineage-associated genomic marker. Both AdeIJ-derived subpopulations also harboured a single fused p1/p2 plasmid, in contrast to the two separate plasmids present in the parental wildtype, Δ*adeAB*, and Δ*adeIJ* strains. Collectively, these findings reveal shared structural genomic alterations among the AdeIJ-derived subpopulations, including the *adeIJ* deletion, tRNA-Gln repeat contraction and p1/p2 plasmid fusion, alongside an IS*Aba11* insertion in *gne1* that distinguishes the AdeIJ^MN^. The *gne1* insertion represents a potential genetic determinant of the differences in membrane-associated phenotypes and antibiotic susceptibility between the two subpopulations, although its functional contribution remains to be established.

### Antibiotic susceptibility profiles differ between AdeIJ subpopulations

To assess whether the phenotypic diversification in the Δ*adeIJ* background was associated with altered antibiotic susceptibility, we performed agar-based spot susceptibility assays using the wildtype, Δ*adeAB*, Δ*adeIJ*, AdeIJ^MP^, and AdeIJ^MN^ strains (Fig 2). Compared with the parental Δ*adeIJ* strain, both AdeIJ^MP^, and AdeIJ^MN^ exhibited increased tolerance to tigecycline and tetracycline, but not doxycycline (Fig 2, Table 1), with no obvious differences between the two subpopulations. In contrast, AdeIJ^MP^ exhibited increased tolerance to several β-lactams, including carbapenems (meropenem and doripenem), cephalosporins, (cefotaxime, cefsulodin, and ceftriaxone), and penicillins (amoxicillin, ampicillin, oxacillin and piperacillin), compared with AdeIJ^MN^ and the parental Δ*adeIJ* strain. However, its susceptibility to cefradine and cephalexin was comparable to that of the parental Δ*adeIJ* strain. AdeIJ^MP^ also exhibited increased tolerance to fluoroquinolones but showed susceptibility profiles comparable to parental Δ*adeIJ* strain when exposed to aminoglycosides, macrolides, phenicols, sulfamethoxazole. Conversely, AdeIJ^MN^ exhibited increased susceptibility to aminoglycosides and macrolides relative to the parental Δ*adeIJ* strain. Given the distinct membrane-associated phenotypes of these subpopulations and the identification of an insertion in the putative *gne1* gene in AdeIJ^MN^, we further examined their susceptibility to polymyxins, which interact directly with lipopolysaccharide (LPS) [52 Sabnis 2021], and to bacitracin, rifampicin and vancomycin, which exhibit limited penetration across the Gram-negative outer membrane [53 Nikaido 1989]. Notably, AdeIJ^MN^ exhibited reduced tolerance to these compounds, consistent with the altered outer membrane properties, although the contribution of the *gne1* insertion to these susceptibility phenotypes remains to be established. Collectively, these findings reveal distinct antibiotic susceptibility profiles between the two Δ*adeIJ* subpopulations, with AdeIJ^MP^ exhibiting broader tolerance across several antibiotic classes, whereas AdeIJ^MN^ displayed increased susceptibility to polymyxins and compounds with limited outer membrane permeability.

### Differential surface-associated motility and biofilm formation by AdeIJ subpopulations

Given the involvement of CPS in swarming motility and biofilm formation [54 McQueary 2012, 55 Lees-Miller 2013], we investigated these phenotypes in the AdeIJ-derived subpopulations. Under standard LB conditions, AdeIJ^MN^ exhibited reduced growth under static conditions, despite comparable growth in LB liquid broth to those of other strains (Fig 3B, Fig 4A). Despite this growth disadvantage, AdeIJ^MN^ formed significantly more biofilm than the other strains (Fig 4A). Following exposure to 0.25 μg/mL tigecycline, both AdeIJ^MN^ and AdeIJ^MP^ exhibited enhanced growth under static conditions compared with the other strains (Fig. 4B). However, tigecycline exposure reduced biofilm formation by AdeIJ^MP^, whereas AdeIJ^MN^ maintained biofilm levels comparable to those of the wildtype and parental Δ*adeIJ* strains (Fig. 4C). Both AdeIJ-derived subpopulations also exhibited reduced swarming motility relative to the other strains (Fig. 4D). Although AdeIJ^MP^ showed a modest increase in motility compared with AdeIJ^MN^, this difference did not reach statistical significance (*P* = 0.06) (Fig. 4D). Collectively, these findings reveal distinct biofilm-associated phenotypes between the two subpopulations. AdeIJ^MN^ exhibited enhanced biofilm formation under standard conditions and retaining biofilm-forming capacity following tigecycline exposure, whereas both subpopulations displayed reduced swarming motility.

**Fig 4.**
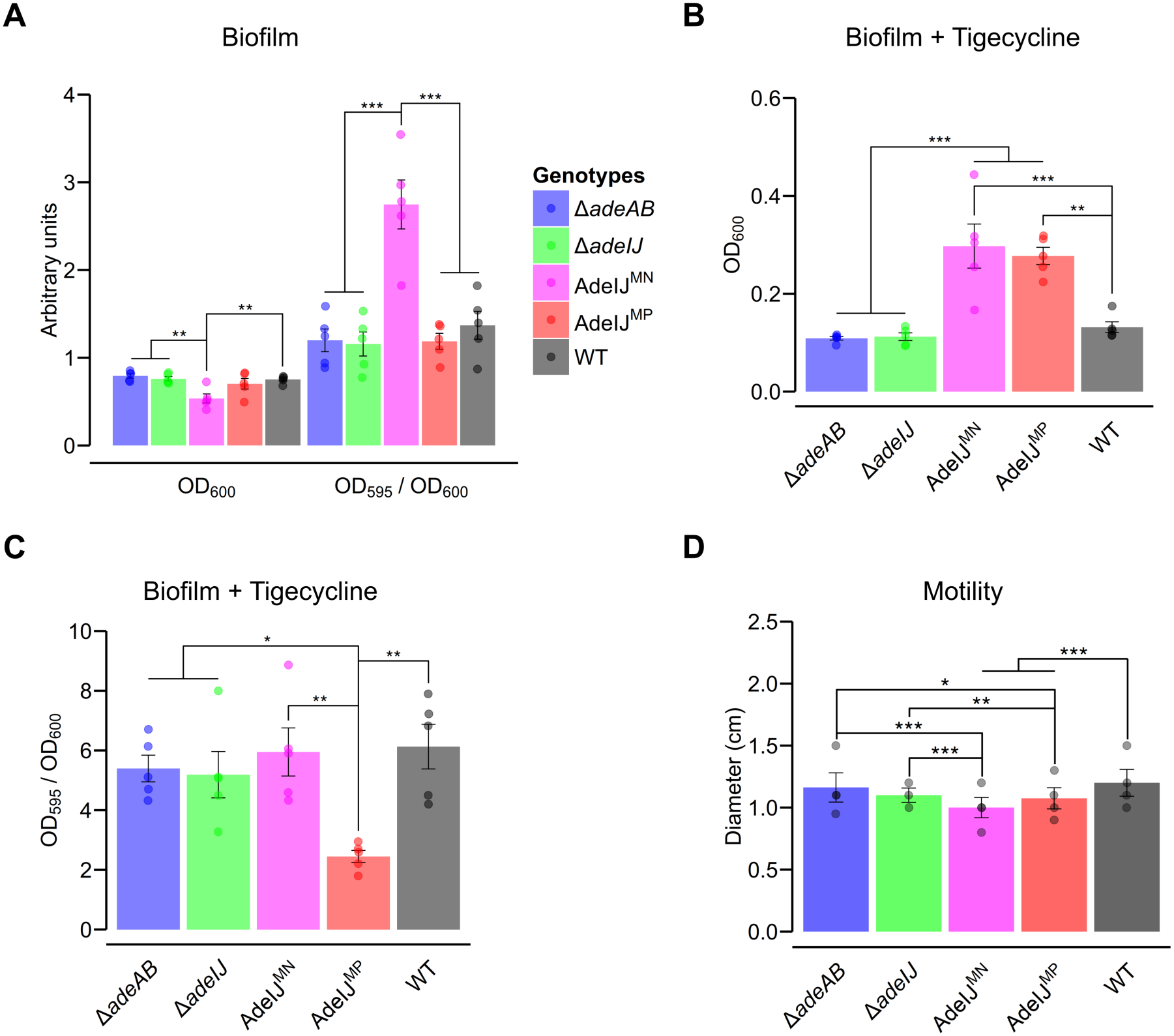
Biofilm formation under standard growth conditions and tigecycline exposure. (A) Absorbance of static cultures grown in LB and corresponding quantification of biofilm biomass (OD_595_/OD_600_). (B) Absorbance of static cultures grown in LB in supplemented with 0.25 μg/mL tigecycline. (C) Quantification of biofilm biomass (OD_595_/OD_600_) under tigecycline exposure. Black dots represent individual biological replicates, and bars indicate the means ± SEM from at least five independent biological experiments. Statistical significance was determined by one-way ANOVA followed by Tukey’s honest significant differences (HSD) post hoc test (\**P* < 0.05, \*\**P* < 0.01, \*\*\**P* < 0.001). (D) Swarming motility. Data represent individual biological replicates (black dots) and the mean ± SEM from at least three independent biological experiments. Statistical significance was determined by one-way ANOVA followed by Tukey’s HSD post hoc test (\**P* < 0.05, \*\**P* < 0.01, \*\*\**P* < 0.001).

### Reduced growth fitness of AdeIJ^MN^ under serum-containing and mammalian cell culture conditions

Given the role of CPS in protecting bacteria against innate immune defences [51 Klimkaite 2026], we first assessed the growth of the Δ*adeIJ* subpopulations in LB broth supplemented with 50% adult bovine serum (ABS). All strains exhibited comparable growth in LB broth (Fig 3B). However, AdeIJ^MN^ showed impaired growth in the presence of ABS, whereas AdeIJ^MP^ grew comparably to the parental Δ*adeIJ* and wildtype strains (Fig 5A). We further examined growth in Dulbecco’s modified Eagle’s medium (DMEM) and Roswell Park memorial Institute (RPMI) 1640 medium, both commonly used for mammalian cell culture. Consistent with its serum-sensitive phenotype, AdeIJ^MN^ also showed markedly reduced growth in both media (Fig 5B-5C). Although AdeIJ^MP^ exhibited growth comparable to that of the parental Δ*adeIJ* and wildtype strains in ABS-supplemented LB, it showed pronounced growth impairment in both DMEM and RPMI1640 relative to the parental Δ*adeIJ* strain. Analysis of growth parameters, including the μₘₐₓ, *T*_μmax_, lag time, and OD_max_ further revealed significant differences between the strains (Fig S5). Collectively, these findings indicate that AdeIJ^MN^ exhibits pronounced growth defects under serum-containing and mammalian cell culture conditions, whereas AdeIJ^MP^ displayed a more restricted, medium-dependent growth impairment.

**Fig 5.**
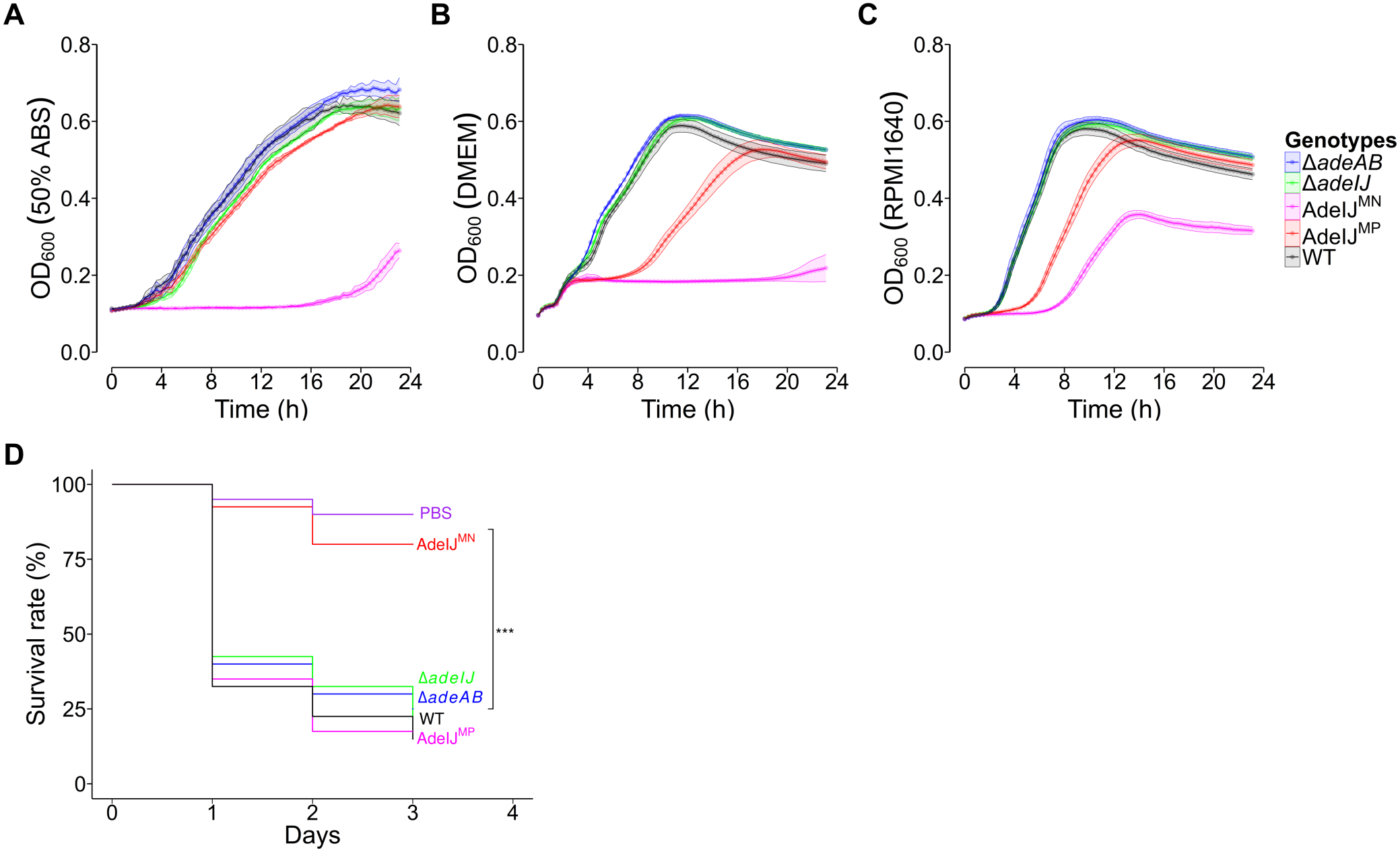
Distinct host-associated growth and virulence phenotypes of *A. baumannii* strains. Growth curves of *A. baumannii* strains in (A) LB broth supplemented with 50% adult bovine serum (ABS), (B) Dulbecco’s modified Eagle’s medium (DMEM), and (C) Roswell Park Memorial Institute (RPMI) 1640 media. Data are presented as means ± SEM from at least three independent biological replicates. (D) Survival of *G. mellonella* larvae following infection with the indicated *A. baumannii* strains. Survival distributions were compared using the log-rank test. Pairwise log-rank tests were performed for all group comparisons, with *P* values adjusted using the Benjamini–Hochberg (BH) procedure to control the false discovery rate. *** *P* < 0.001.

### Attenuated virulence of AdeIJ^MN^ in the *G. mellonella* infection model

To determine whether the impaired growth of AdeIJ^MN^ under serum-containing conditions was associated with reduced virulence, we assessed the pathogenicity of the Δ*adeIJ* morphotypes using the *G. mellonella* infection model [34 Peleg 2009]. PBS-injected larvae showed less mortality over the 72-h observation period (Fig 5D). In contrast, infection with the wildtype, Δ*adeAB* and parental Δ*adeIJ* strains resulted in more than 50% larval mortality within 24 h. Infection with AdeIJ^MP^ resulted in near-complete larval mortality by 72 h. In striking contrast, AdeIJ^MN^ exhibited significantly attenuated virulence, with larval survival remaining comparable to that of the PBS-injected control at 72 h post-infection. These findings demonstrate a marked reduction in the virulence of AdeIJ^MN^ in *G. mellonella* infection model.

### Expression of biofilm- and virulence-associated genes

Given that AdeIJ^MN^ harboured an IS*Aba11* insertion in *gne1* and exhibited enhanced biofilm formation, attenuated virulence and altered antibiotic susceptibility while retaining increased tigecycline tolerance, we investigated the expression of genes associated with cell envelope biogenesis, biofilm formation, and virulence. These included genes involved in surface polysaccharide and membrane biogenesis, such as *lpxL*, encoding a lipid A acetyltransferase [56 Boll 2015], *gnaA*, *galU*, and *wzc*, which are located within KL3 capsular locus alongside H0N29_18290 [50 Cahill 2022], and *mlaE*, encoding a transmembrane component of the MlaFEDB ABC transporter complex in maintaining membrane lipid asymmetry [57 Noel 2024]. We also examined genes associated with surface structures and biofilm formation, including *csuC* encoding a component of the Csu chaperone-usher pilus system [58 Tomaras 2003] *pilA* and *pilO* encoding a type IV pilin and a type IV biogenesis protein, respectively [59 Ronish 2019], and genes encoding cell surface or outer membrane-associated proteins, including *bap* (biofilm-associated protein) [60 Loehfelm 2008], *pgaB* (poly-β-1,6-N-acetyl-D-glucosamine-associated protein) [61 Choi 2009], and *ompA* (outer membrane protein A) [62 Gaddy 2009].

As a baseline comparison, inactivation of *adeAB* or *adeIJ* did not substantially alter the expression of genes associated with KL3 capsule biosynthesis (*gnaA*, *galU*, and *wzc*), the Mla system or LOS biosynthesis (Fig S6). Among the genes examined, only *pgaB* showed significant upregulation in the Δ*adeIJ* strain (ΔΔC_T_ = 0.53 ± 0.21, *P* < 0.05; Figs S6C, S6D). In comparison, AdeIJ^MP^, which retains an intact *gne1* coding sequence, exhibited modestly increased expression of KL3-associated genes, although only *gnaA* was significantly upregulated relative to the wildtype strain (ΔΔC_T_ = 0.79 ± 0.24, *P* < 0.01; Fig S7A). Notably, disruption of *gne1* in AdeIJ^MN^ did not result in reduced expression of the other genes examined within the KL3 locus (Fig S7B). However, AdeIJ^MN^ showed significantly reduced expression of several biofilm- and pili-associated genes, including *csuC* (ΔΔC_T_ = −0.57 ± 0.17, *P* < 0.01), *bap* (ΔΔC_T_ = −1.98 ± 0.17, *P* < 0.001), *pilA* (ΔΔC_T_ = −1.24 ± 0.17, *P* < 0.001), and *pilO* (ΔΔC_T_ = −0.99 ± 0.17, *P* < 0.001; Fig S7D). In contrast, *pgaB* expression was significantly increased by approximately 3.3-fold (ΔΔC_T_ = 1.72 ± 0.17, *P* < 0.001; Fig S7D). This contrasting expression pattern suggests that increased *pgaB* expression may contribute to the enhanced biofilm formation of AdeIJ^MN^, potentially offsetting the reduced expression of other biofilm-associated genes involved in Csu pili, type IV pili and Bap production. Notably, *pgaB* expression was also significantly elevated in AdeIJ^MP^ (ΔΔC_T_ = 3.48 ± 0.24, *P* < 0.001; Fig S7C), whereas the parental Δ*adeIJ* strain exhibited lower *pgaB* expression than either AdeIJ-derived subpopulation (Figs 6A, 6B, S6D).

**Fig 6.**
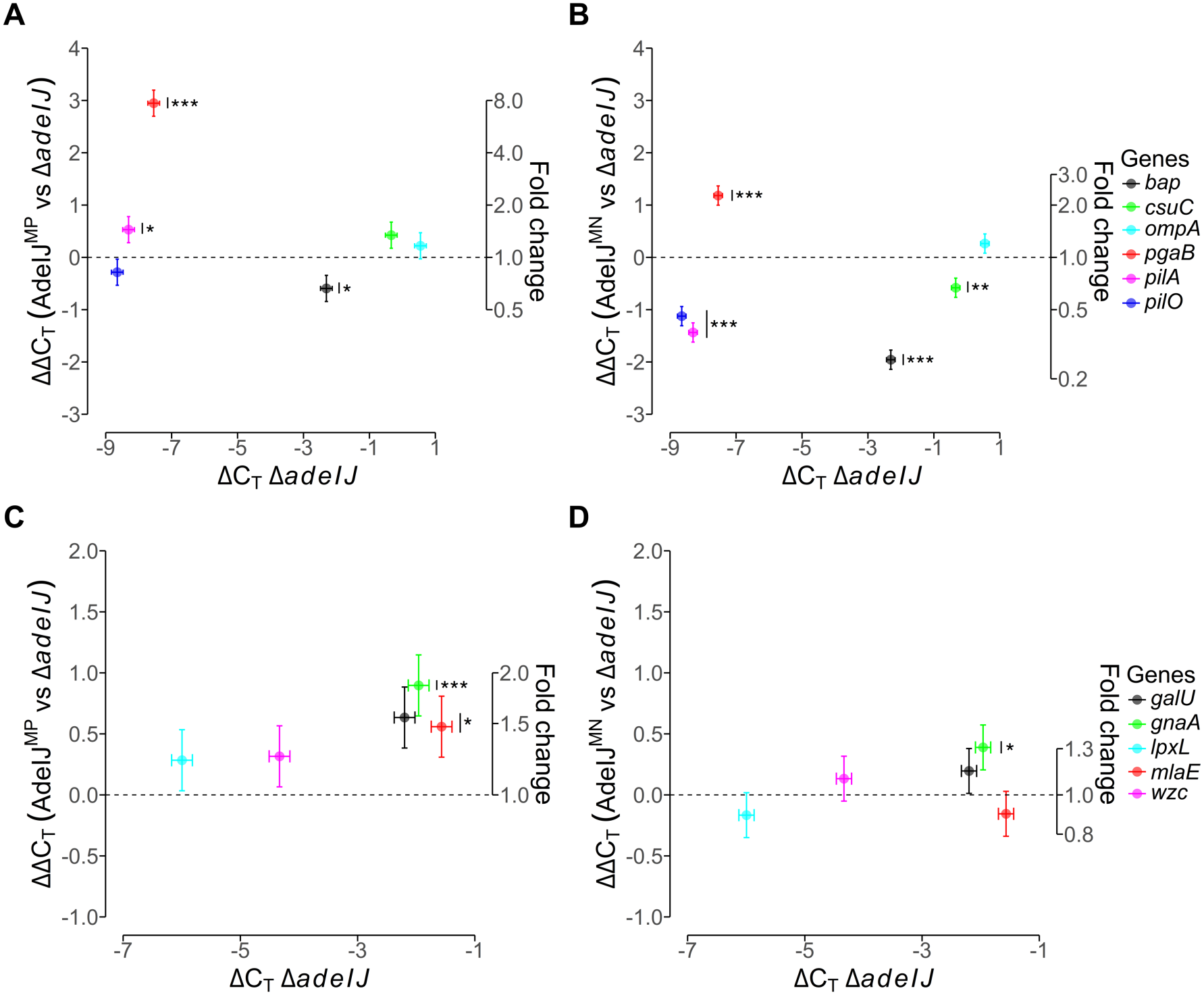
Expression of genes associated with cell envelope biogenesis and surface structures in AdeIJ-derived subpopulations. Gene expression profiles of (A,C) AdeIJ^MP^ and (B,D) AdeIJ^MN^, relative to their parental Δ*adeIJ* strain following growth in LB broth. (A, B) Expression of genes encoding surface-associated proteins and pili. (C, D) Expression of genes associated with KL3 capsular polysaccharide biogenesis (*galU*, *gnaA*, and *wzc*), lipooligosaccharide (LOS) biogenesis (*lpxL*) and the maintenance of lipid asymmetry (*mlaE*). Data points and error bars represent estimated marginal means ± standard errors from at least three independent biological replicates. Statistical significance was assessed using Tukey-adjusted post hoc pairwise comparisons of each AdeIJ-derived subpopulation against the Δ*adeIJ* strain (* *P* < 0.05, ** *P* < 0.01, *** *P* < 0.001).

We next compared the expression profiles of the AdeIJ-derived subpopulations directly with their parental Δ*adeIJ* strain (Fig 6). Consistent with the comparison against the wildtype strain, disruption of *gne1* in AdeIJ^MN^ did not reduce the expression of the other KL3-associated genes examined (Fig 6D). Instead, *gnaA* was significantly upregulated relative to the parental Δ*adeIJ* strain (ΔΔC_T_ = 0.39 ± 0.18, *P* < 0.05), corresponding to an approximately 1.3-fold increase (Fig 6D). AdeIJ^MP^ also exhibited increased expression of KL3-associated genes, with significant upregulation of *galU* (ΔΔC_T_ = 0.63 ± 0.25, *P* < 0.05) and *gnaA* (ΔΔC_T_ = 0.90 ± 0.25, *P* < 0.001) relative to the parental strain (Fig 6D). Furthermore, AdeIJ^MN^ showed significantly reduced expression of the same biofilm- and pili-associated genes relative to Δ*adeIJ*, *csuC* (ΔΔC_T_ = −0.58 ± 0.17, *P* < 0.01), *bap* (ΔΔC_T_ = −1.96 ± 0.18, *P* < 0.001), *pilA* (ΔΔC_T_ = −1.44 ± 0.18, *P* < 0.001), and *pilO* (ΔΔC_T_ = −1.12 ± 0.18, *P* < 0.001) (Fig 6B). Together, these findings demonstrate that the two AdeIJ-derived subpopulations have distinct transcriptional profiles of cell envelope- and biofilm-associated genes. In particular, increased *pgaB* expression was a shared feature of both morphotypes, whereas AdeIJ^MN^ showed reduced expression of several genes associated with pili and surface attachment.

### Distinct NPN accumulation profiles in the Δ*adeIJ* subpopulations

Inactivation of *adeIJK* in *A. baumannii* ATCC17978 has been reported to increase NPN accumulation, a commonly used fluorescent probe for assessing outer membrane integrity [14 Leus 2020]. We therefore investigated whether AdeIJK contributes to NPN efflux in ATCC19606. The Δ*adeIJ* mutant exhibited only a modest increase in NPN fluorescence relative to the wildtype strain (Fig S8). Notably, the two Δ*adeIJ*-derived subpopulations displayed distinct NPN accumulation profiles compared with their parental Δ*adeIJ* strain (Fig S8). AdeIJ^MN^ showed a pronounced elevation in fluorescence following NPN addition, whereas AdeIJ^MP^ exhibited reduced fluorescence (Fig S8). These contrasting profiles suggest that the two subpopulations differ in NPN accumulation, potentially reflecting differences in outer membrane permeability or other aspects of envelope physiology. The elevated NPN fluorescence in AdeIJ^MN^ is consistent with increased NPN access to the cell envelope and may be associated with the greater susceptibility of this subpopulation to several antibiotics and its attenuated virulence (Fig. 2, Fig. 5, Fig S5). Given the IS*Aba11* insertion identified in *gne1* in AdeIJ^MN^, disruption of this gene may contribute to the altered envelope-associated phenotype, although its functional role remains to be established.

## Discussion

Efflux pumps are widely recognized as key determinants of intrinsic and acquired antibiotic resistance in *A. baumannii*, but accumulating evidence suggests that their functions extend beyond drug export to broader roles in cellular physiology and stress adaptation [15 Foong 2026, 63 Vila 2007]. Notably, the Δ*adeIJ* strain exhibited greater tigecycline tolerance than the Δ*adeAB* and wildtype strains during both initial and subsequent exposures (Fig. 1B, Table 1). Tigecycline exposure was also associated with the emergence of two morphologically distinct Δ*adeIJ* subpopulations, designated AdeIJ^MP^ (opaque) and AdeIJ^MN^ (transparent) (Fig. 1C). Whole genome sequencing identified a 1,101-bp IS*Aba*11 insertion within the H0N29_18290, a putative *gne1* coding sequence, in AdeIJ^MN^ (Fig S3B). Given the established roles of CPS in colony opacity and virulence in *A. baumannii* [20 Chin 2018, 64 Tierney 2021], altered surface polysaccharide composition may contribute to the translucent morphology, increased antibiotic susceptibility, impaired growth on MacConkey agar and under host-mimicking conditions, and attenuated virulence of AdeIJ^MN^ observed in our study (Fig. 1C, Fig. 2, Fig. 3, Fig. 5). Consistent with a possible alteration in cell envelope properties, AdeIJ^MN^ also exhibited markedly increased NPN fluorescence compared with the parental Δ*adeIJ* strain, whereas AdeIJ^MP^ showed reduced fluorescence (Fig S8). The elevated fluorescence in AdeIJ^MN^ may reflect increased access of NPN to the cell envelope, potentially indicating altered outer membrane permeability. Such changes could contribute to the increased susceptibility of AdeIJ^MN^ to several antibiotics. However, the direct contribution of the *gne1* insertion to these phenotypes, and the extent to which altered outer membrane permeability accounts for the differences in NPN accumulation, remains to be established.

Insertion sequence (IS)-mediated disruption of genes involved in cell envelope biogenesis can contribute to antimicrobial adaptation [65 Olmeda-Lopez 2021; 66 Moffatt 2011, 67 Kamoshida 2022]. In *A. baumannii*, subinhibitory tetracycline exposure has been shown to increase IS*Aba*11 insertion frequency in *lpxC* [65 Olmeda-Lopez 2021]. IS*Aba*11 insertions and other mutations in *lpxACD* has also been associated with altered lipid A biosynthesis and colistin resistance [66 Moffatt 2011, 67 Kamoshida 2022,]. However, LOS-deficient mutants can exhibit collateral sensitivity to other antibiotics, including meropenem, rifampicin, and vancomycin. Similarly, AdeIJ^MN^ showed increased susceptibility to rifampicin, vancomycin, meropenem, and colistin (Fig 2). Notably, its increased colistin susceptibility contrasts with the resistance reported in some LOS-deficient mutants, suggesting that the effects of cell envelope alterations may depend on the specific genetic lesion and its consequences for outer membrane composition. IS-mediated disruption of capsule biosynthesis can also have profound effects on virulence [68 Talyansky 2021]. In hypervirulent *A. baumannii* HUMC1, disruption of *gtr6* in the KL22 capsule locus by IS*Aba*13 alters a β-D-N-acetylglucosamine side chain, resulting in a marked change in virulence. The absence of this capsular sugar residue impairs immune clearance and increases virulence [68 Talyansky 2021]. In contrast, the IS*Aba*11 insertion in *gne1* in AdeIJ^MN^ was associated with attenuated virulence relative to strains retaining an intact *gne1* coding sequence (Fig. 5). These contrasting observations highlight how the effects of IS-mediated disruption on virulence and antibiotic resistance genes may depend on the specific capsule biosynthesis gene affected and the resulting changes in capsule composition. The *gne1* insertion may therefore contribute to the altered envelope-associated phenotypes and antibiotic susceptibility of AdeIJ^MN^. However, its effects on capsule composition and LOS structure require further investigation.

Antibiotic resistance and tolerance can be associated with fitness costs in bacteria. Both Δ*adeIJ* morphotypes exhibited increased tolerance to tigecycline and tetracycline, but not doxycycline, compared with the parental Δ*adeIJ* strain, while AdeIJ^MP^ also showed enhanced tolerance to the carbapenems meropenem and doripenem (Fig 2). Similar patterns of cross-resistance following tigecycline exposure have been reported in other Gram-negative bacteria. In *Escherichia coli*, tigecycline resistance can confer cross-resistance to other tetracyclines, potentially through upregulation of the RND-type AcrAB efflux pump [44 Haeili 2022]. Similarly, tigecycline exposure in *Klebsiella pneumonia* has been associated with increased tolerance several antibiotic classes, potentially through downregulation of the porins OmpK35 and OmpK36 [69 Park 2025]. Notably, although AdeIJ^MN^ exhibited enhanced growth under tigecycline and tetracycline exposure relative to the parental Δ*adeIJ* strain (Fig 2), it showed impaired growth under host-mimicking conditions, attenuated virulence and altered susceptibility to several other antibiotics (Figs 2 and 5). These phenotypes were accompanied by increased biofilm formation under standard conditions (Fig 4A), suggesting a possible trade-off between antimicrobial tolerance and other aspects of bacterial fitness. Interestingly, AdeIJ^MN^ also exhibited relatively enhanced growth under static conditions in the presence of sub-MIC tigecycline compared with the wildtype and other RND knockout strains (Fig 4B). However, biofilm formation under tigecycline exposure was comparable among the strains (Fig 4C). Thus, the enhanced growth of AdeIJ^MN^ under static tigecycline exposure does not appear to be explained by increased biofilm formation under these conditions. Instead, its distinct growth phenotype may reflect alternative adaptive responses to tigecycline stress, potentially associated with its altered biofilm-forming capacity. The mechanism underlying this phenotype, and the contribution of biofilm formation to tigecycline tolerance in AdeIJ^MN^, remain to be established. Collectively, these findings highlight the complex relationship between antimicrobial tolerance, efflux activity, membrane permeability, and bacterial fitness, and suggest that the physiological consequences of tigecycline exposure may vary across species and antibiotic exposure conditions.

The mechanisms underlying phenotypic diversification following *adeIJ* inactivation remain unclear. However, disruption of *adeIJ* may alter cellular homeostasis, stress responses and metabolic activity, thereby influencing bacterial adaptation and phenotypic plasticity [13 Jiang 2019, 14 Leus 2020, 15 Foong 2026]. Consistent with this possibility, *adeIJ* inactivation has been associated with elevated intracellular ROS levels and increased susceptibility to oxidative, nitrosative, and copper stress compared with the wildtype and Δ*adeAB* strains [15Foong 2026]. Endogenous oxidative stress can also promote bacterial mutagenesis and contribute to the emergence of antibiotic resistance [70 Carvajal-Garcia 2023]. Furthermore, given that both tigecycline and chloramphenicol inhibit protein synthesis, the increased tolerance observed in Δ*adeIJ* may be associated with the altered prophage-related responses [15 Foong 2026]. In this context, we observed enrichment of conserved prophage-associated genes in Δ*adeIJ*, although their contribution to tigecycline tolerance remains to be established. This possibility is consistent with emerging evidence that prophages contribute to antibiotic stress responses and environmental adaptation in *A. baumannii* [71 Liao 2024, 72 Lucidi 2024]. Collectively, these findings highlight the contribution of AdeIJK to cellular stress homeostasis and further implicate this efflux pump in shaping population heterogeneity.

## Conclusion

In summary, our study demonstrate that low-dose tigecycline exposure is associated with altered antibiotic susceptibility and phenotypic diversification in *A. baumannii*. The emergence of distinct Δ*adeIJ* subpopulations highlight the potential for antibiotic exposure to generate heterogeneous responses, including cross-resistance and collateral sensitivity. Furthermore, our findings extend the physiological role of AdeIJK beyond antimicrobial efflux, implicating it in cellular adaptation and phenotypic heterogeneity. Further studies are needed to establish the molecular mechanisms underlying these responses and determine their implications for the evolution and treatment of MDR *A. baumannii*.

## Data availability

All data generated or analysed during this study are included in this published article and its supplementary information file. The whole-genome sequencing data generated in this study have been deposited in the NCBI database under two BioProject. The parental wildtype (BioSample SAMN56684667; assembly accession JBWVBV000000000), Δ*adeAB* (SAMN56684669; JBWVBT000000000), and Δ*adeIJ* (SAMN56684670; JBWVBS000000000) strains are available under BioProject PRJNA1442075, with Illumina short-read data (SRR37901573–SRR37901576) and ONT long-read data (SRR40252544–SRR40252546).

The AdeIJ-derived subpopulations AdeIJ^MN^ (BioSample SAMN52853901; Illumina run SRR35835051; ONT run SRR35835052; assembly JBRUSC000000000) and AdeIJ^MP^ (BioSample SAMN52853935; Illumina run SRR35835065; ONT run SRR35835066; assembly JBRUSG000000000) are available under BioProject PRJNA1041744. All strain-specific accession numbers are summarized in Table S4.

## Author contributions

**Conceptualization:** Heng-Keat Tam, Wuen Ee Foong,

**Formal analysis:** Yingqi Jin, Jiabin Huang, Wuen Ee Foong, Heng-Keat Tam

**Funding acquisition:** Heng-Keat Tam

**Investigation:** Yingqi Jin, Yue Chen, Jiabin Huang, Heng-Keat Tam

**Methodology:** Yingqi Jin, Jiabin Huang, Wuen Ee Foong, Heng-Keat Tam

**Project administration:** Heng-Keat Tam

**Supervision:** Wuen Ee Foong, Heng-Keat Tam, Jer Ping Ooi

**Validation:** Yingqi Jin, Jiabin Huang, Heng-Keat Tam

**Visualization:** Yingqi Jin, Jiabin Huang, Heng-Keat Tam

**Writing – original draft:** Wuen Ee Foong, Heng-Keat Tam

**Writing – review & editing:** Yingqi Jin, Wuen Ee Foong, Heng-Keat Tam, Jiabin Huang

## Acknowledgements

This work was supported by grants from the National Natural Science Foundation of China (W2532023). The funders had no role in study design, data collection, interpretation, or the decision to submit the work for publication.

## Supporting information

Supplementary data associated with this article can be found in Supplementary Information.

