## Supplementary Figures S1-S8 for "Association of AdeIJK inactivation with phenotypic heterogeneity and stress adaptation in *Acinetobacter baumannii*"

*Corresponding authors and shared last author. E-mail: j.huang@uke.de, tamhk60@hotmail.com

**Fig S1. Drug resistance profiles of wildtype and RND efflux pump knockout strains of *A. baumannii* ATCC19606.** Cells were serially diluted (left to right: $OD_{600}$ $10^{-1}$-$10^{-6}$) and spotted onto LB agar supplemented with the indicated compounds. Representative results from at least three independent experiments are shown.

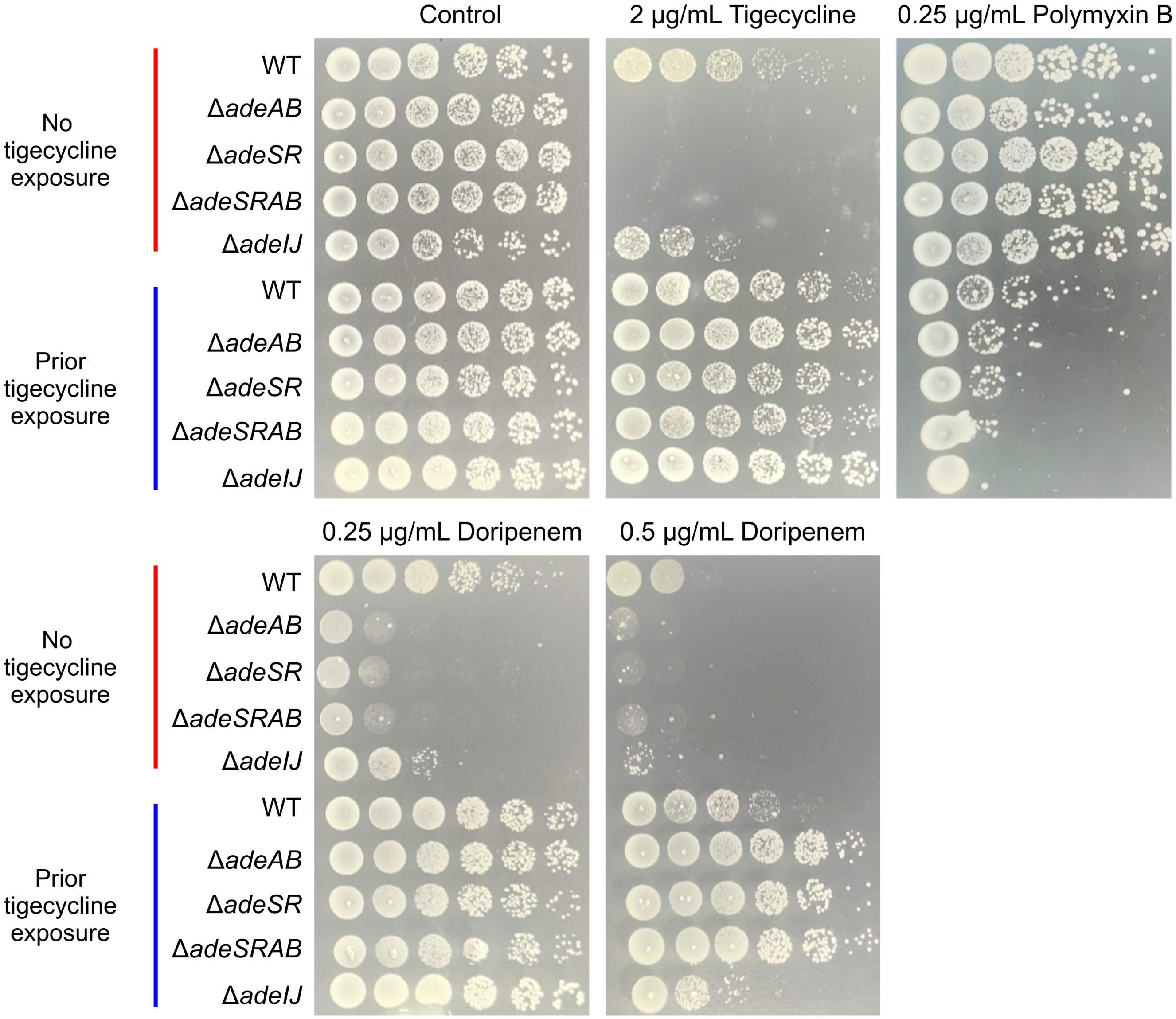

**Fig S2. Quantification of growth parameters in MacConkey broth.** (A) lag time (h), (B) maximum growth rates ($\mu_{max}$, $h^{-1}$), (C) time to reach μmax ($T_{\mu max}$, h) and (D) maximum $OD_{600}$. Black dots represent individual replicates; bars indicate the mean ± SEM from at least three independent biological experiments. Statistical significance was assessed using Dunnett’s test. ***$P < 0.001$; **$P < 0.01$; *$P < 0.05$.

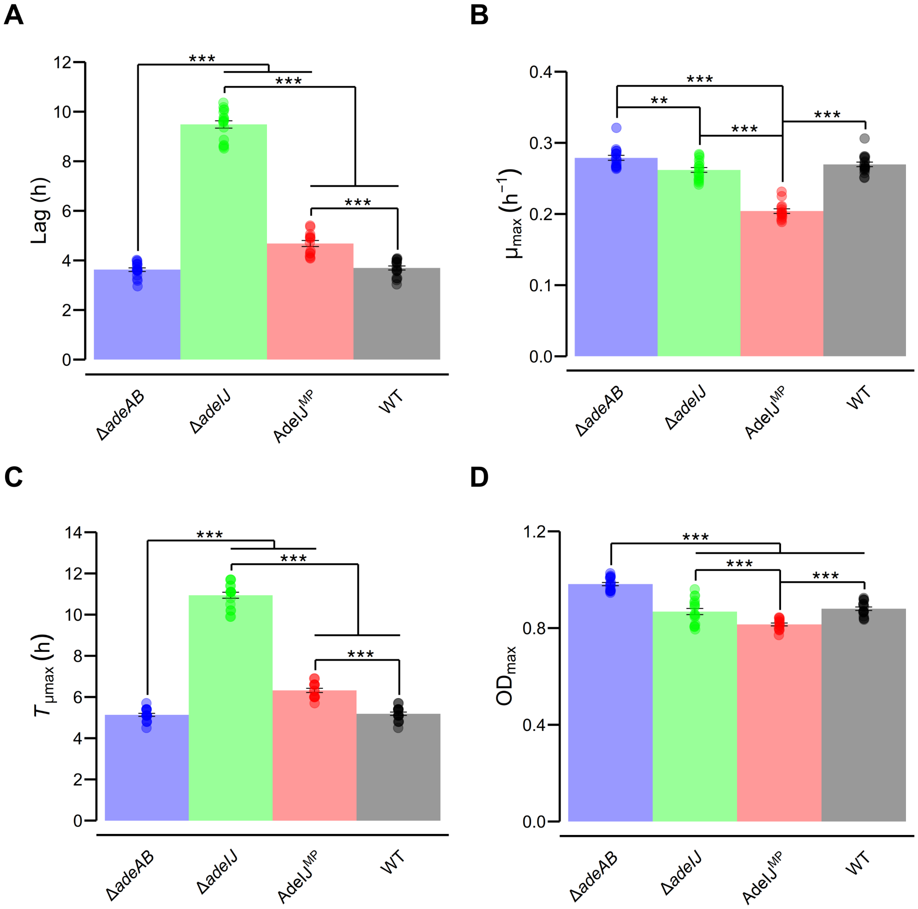

**Fig S3. Genomic alterations identified in the Δ*adeIJ* subpopulations by whole-genome sequencing.** Schematic representation of genomic rearrangements identified by comparative whole-genome sequencing of the $AdeIJ^{MP}$ and $AdeIJ^{MN}$ subpopulations relative to the reference genome of *A. baumannii* ATCC19606 (CP059040). (A) A shared 4443-bp deletion spanning the *adeIJ* locus, resulting in the complete loss of *adeI* and *adeJ* and alteration of the adjacent *adeK* sequence. (B) An $AdeIJ^{MN}$-specific 1101-bp IS*Aba11* insertion within the putative *gne1* coding sequence (H0N29_18290), located approximately 96 bp downstream of the start of the coding region. (C) A shared contraction of the tandem tRNA-Gln repeat region, reducing the number of repeat units from four to three. Genomic coordinates are indicated according to the reference genome CP059040. Arrows indicate gene orientation, and asterisks denote altered or disrupted sequences.

# A

**[Reference Genome CP059040]**

```
735319..735669  [YbjQ protein]—————H0N29_03535
                       │
                       ▼ Spacer ~110 bp
735779..737233  [adeK] ◄◄◄◄◄◄◄◄◄◄ H0N29_03540
                  │ Outer membrane channel protein (1455 bp)
                  │ ⚠️ Deletion start: 737224 → ~10 bp lost from 3′ end
                  ▼
737233..740409  [adeJ] ◄◄◄◄◄◄◄◄◄◄ H0N29_03545
                  │ RND permease subunit (3177 bp) ← Fully deleted
                  │
740422..741672  [adeI] ◄◄◄◄◄◄◄◄◄◄ H0N29_03550
                  │ Periplasmic adaptor protein (1251 bp) ← Fully deleted
                  │  Deletion end: 741667
                  ▼
741697..742323  [PAP2 phosphatase]——H0N29_03555
```

**[AdeIJ$^{MP}$ + AdeIJ$^{MN}$]**

```
735319..735669  [YbjQ protein]—————H0N29_03535
                       │
                       ▼ Direct junction (4,443 bp deleted)
735779..737223  [adeK*]◄◄◄◄◄◄◄◄◄ H0N29_03540*
                  │ Truncated protein (~1445 bp, , likely unstable/nonfunctional)
                  │
                  ▼ Jumps to downstream region
741668..742323  [PAP2 phosphatase]——H0N29_03555
```

# B

**[Reference Genome CP059040]**

```
3852968..3853984  [gne1] ◄◄◄◄◄◄◄◄◄◄◄◄ H0N29_18290
                  │ UDP-glucose 4-epimerase (1017 bp)
                  │          │
                  │ ⚠️ Insertion site: 3853883–3853888
                  │ (~96 bp from the 5′ end, within the early coding region)
                  ▼
```

**[AdeIJ$^{MN}$]**

```
3852968..3853882  [gne1-5′] ◄◄◄◄◄◄◄ H0N29_18290*
                  │ Truncated peptide (~32 aa, nonfunctional)
                  │
                  ▼ 1,101-bp ISAba11 insertion
                  [ISAba11] ◄◄◄◄◄◄◄◄◄◄◄◄◄◄◄
                  │ • 100% identical to GenBank: JF309050.1
                  │ • Contains transposase gene (*tnpA*)
                  │ • Flanked by inverted repeats (IRs)
                  │ • Generates a target site duplication (TSD) upon insertion: 5′-TTAAA-3′
                  │
                  ▼ Downstream sequence resumes (but reading frame is disrupted)
3853889..3853984  [gne1-3′] ◄◄◄◄◄◄◄◄ H0N29_18290*
                  │ Residual sequence, incapable of producing a full-length protein
                  │
                  ▼
```

# C

**[Reference Genome CP059040]**

```
3124675..3124749  [tRNA-Gln #1] ◄ H0N29_14850  (75 bp)
                       │
                       ▼ Spacer ~91 bp
3124841..3124915  [tRNA-Gln #2] ◄ H0N29_14855  (75 bp)
                       │
                       ▼ Spacer 1 bp
3124916..3124942  [Spacer]         (27 bp)
3124943..3125017  [tRNA-Gln #3] ◄ H0N29_14860  (75 bp)  Lost due to contraction
3125018..3125037  [Spacer]         (20 bp)
                       │
                       ▼ Spacer 1 bp
3125039..3125113  [tRNA-Gln #4] ◄ H0N29_14865  (75 bp)
```

→ 4 tandem tRNA-Gln genes, total span ~438 bp

**[AdeIJ$^{MP}$ + AdeIJ$^{MN}$]**

```
3124675..3124749  [tRNA-Gln #1] ◄ H0N29_14850
                       │
                       ▼
3124841..3124915  [tRNA-Gln #2] ◄ H0N29_14855
                       │
                       ▼ Direct junction (198 bp contracted)
3125039..3125113  [tRNA-Gln #3*]◄ H0N29_14865*
```

→ 3 tandem tRNA-Gln genes, total span ~240 bp

**Fig S4. Schematic representation of the genomic organization and gene orientation of the KL3 capsular locus in *A. baumannii* ATCC19606, spanning genes H0N29_18285 to H0N29_18380.**

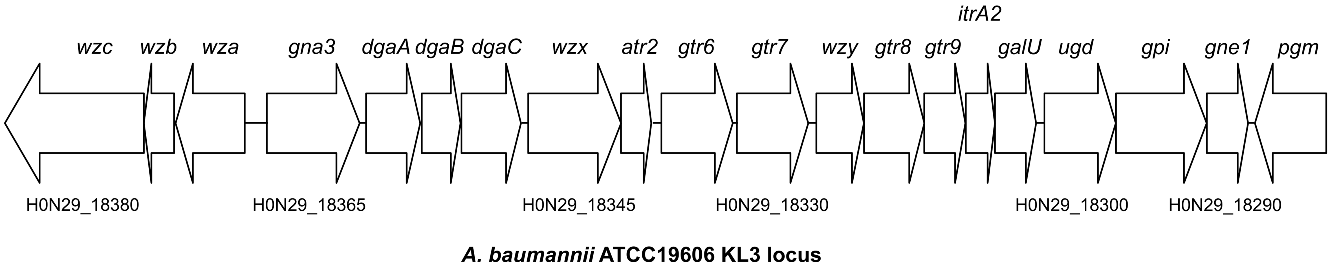

**Fig S5. Quantification of growth parameters in Dulbecco’s modified Eagle’s medium (DMEM) and Roswell Park Memorial Institute (RPMI) 1640 medium.** (A) lag time (h), (B) maximum growth rates ($\mu_{max}$, $h^{-1}$), (C) time to reach μmax ($T_{\mu max}$, h) and (D) maximum $OD_{600}$. Black dots represent individual replicates; bars indicate the mean ± SEM from at least three independent biological experiments. Statistical significance was assessed using Dunnett’s test. $***P < 0.001$; $**P < 0.01$; $*P < 0.05$.

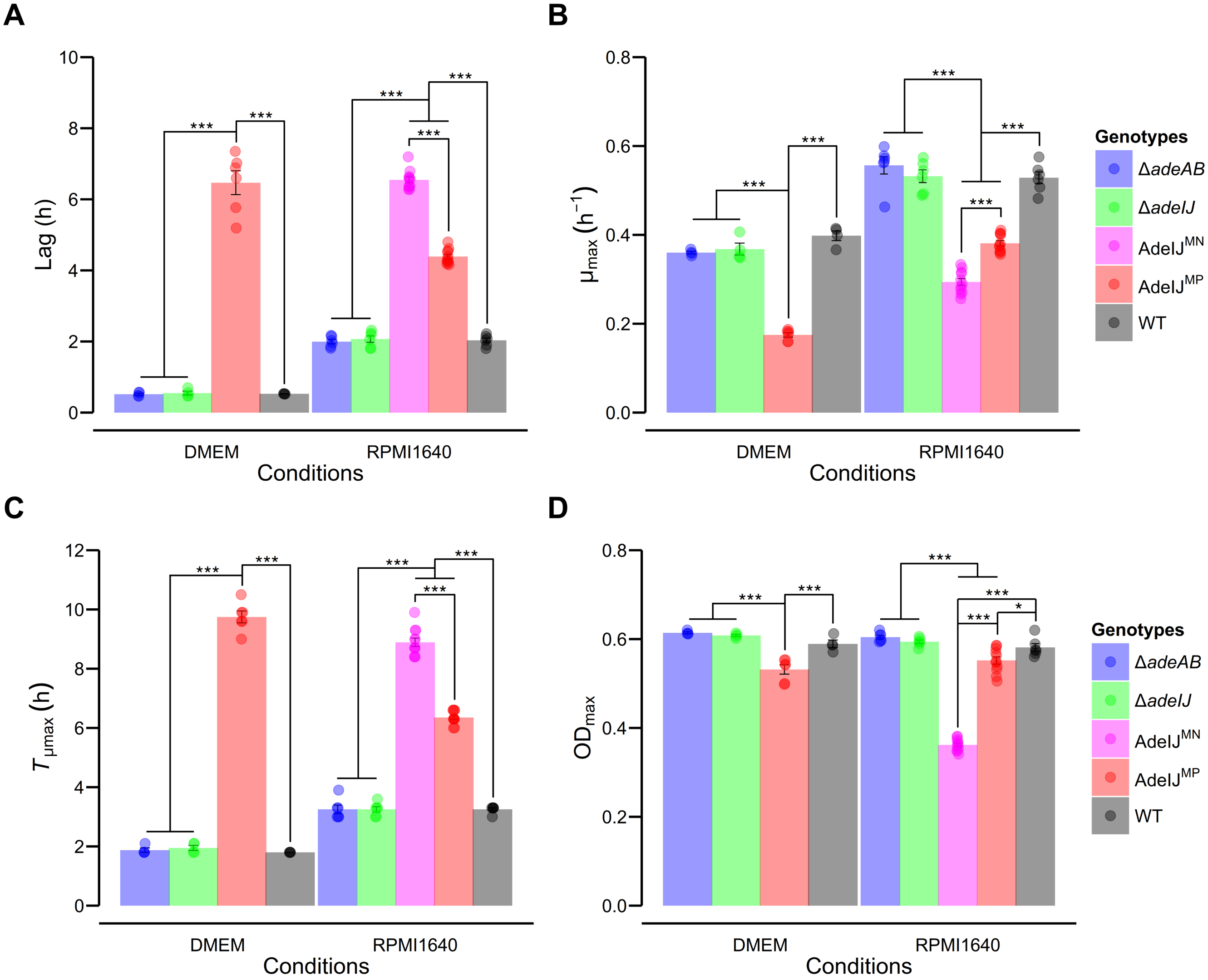

**Fig S6. Expression of genes associated with cell envelope biogenesis and surface structures in RND efflux pump-deficient *A. baumannii* strains.** Gene expression profiles of (A,C) Δ*adeAB* and (B,D) Δ*adeIJ*, relative to the wildtype following growth in LB broth. (A, B) Expression of genes associated with KL3 capsular polysaccharide biogenesis (*galU*, *gnaA*, and *wzc*), lipooligosaccharide (LOS) biogenesis (*lpxL*) and the maintenance of lipid asymmetry (*mlaE*). (C, D) Expression of genes encoding surface-associated proteins and pili. Data points and error bars represent estimated marginal means ± standard errors from at least three independent biological replicates. Statistical significance was assessed using Tukey-adjusted post hoc pairwise comparisons. Asterisks indicate significant differences relative to the wildtype strain ($P < 0.05$). Only *pgaB* in Δ*adeIJ* were significantly upregulated relative to wildtype strain, with $\Delta\Delta C_T$ values of 0.53 ± 0.21, corresponding to approximately 1.4-fold increases in expression.

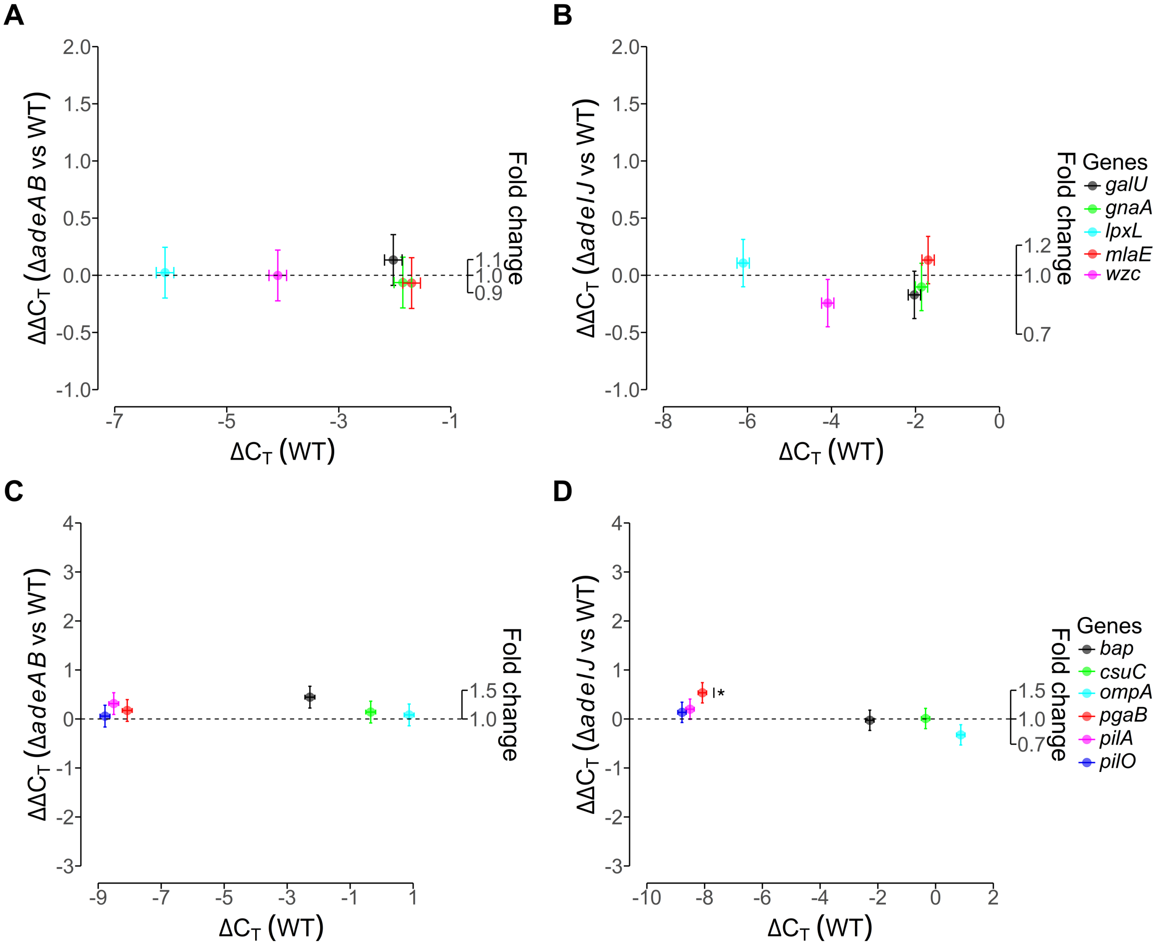

**Fig S7. Expression of genes associated with cell envelope biogenesis and surface structures in AdeIJ-derived subpopulations.** Gene expression profiles of (A,C) $AdeIJ^{MP}$ and (B,D) $AdeIJ^{MN}$, relative to the wildtype following growth in LB broth. (A, B) Expression of genes associated with KL3 capsular polysaccharide biogenesis (*galU*, *gnaA*, and *wzc*), lipooligosaccharide (LOS) biogenesis (*lpxL*) and the maintenance of lipid asymmetry (*mlaE*). (C, D) Expression of genes encoding surface-associated proteins and pili. Data points and error bars represent estimated marginal means ± standard errors from at least three independent biological replicates. Statistical significance was assessed using Tukey-adjusted post hoc pairwise comparisons of each AdeIJ-derived subpopulation against the wildtype strain (* $P < 0.05$, ** $P < 0.01$, *** $P < 0.001$).

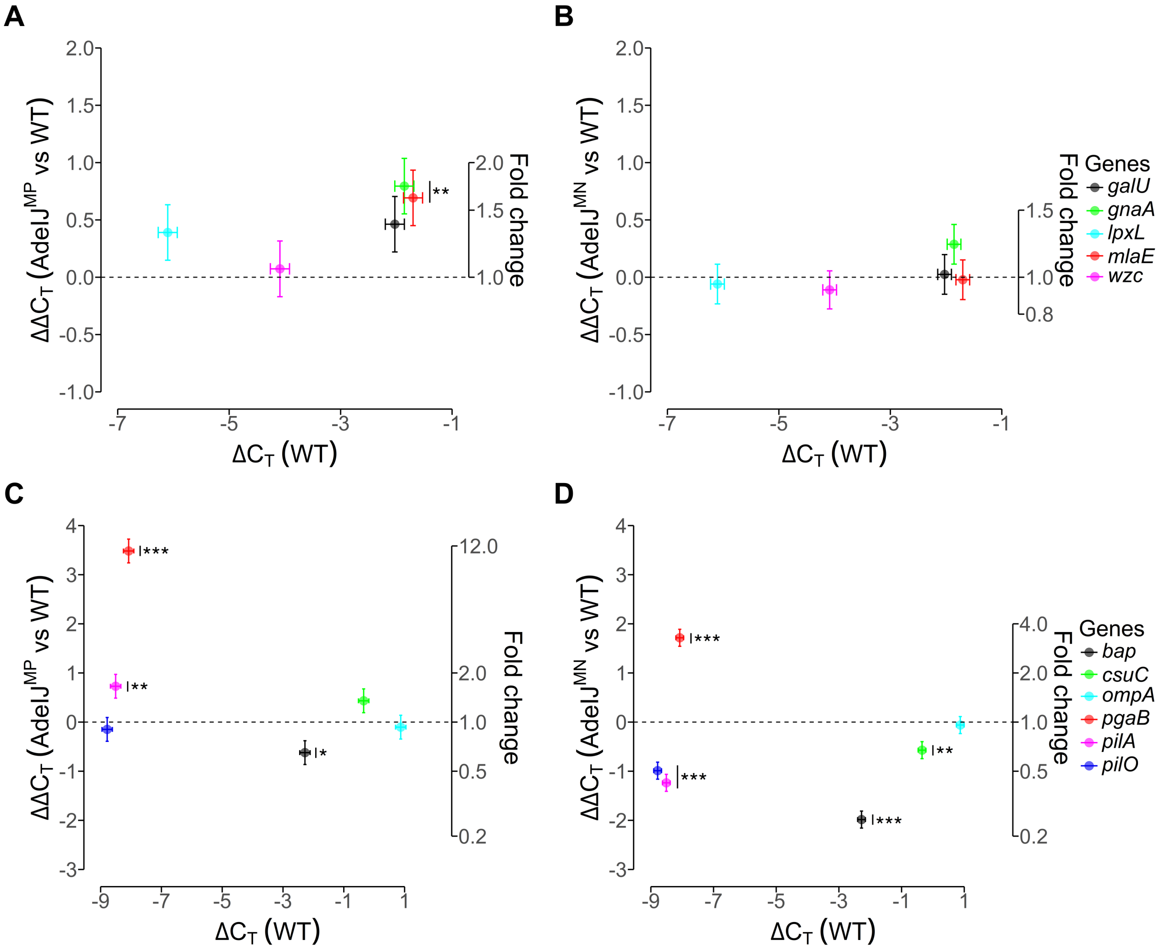

**Fig S8. NPN accumulation profiles in the Δ*adeIJ* subpopulations.** NPN fluorescence was measured over 200 s. Each assay included at least three independent biological experiments. Data represent predicted trajectories, point-wise mean predictions with approximate 95% confidence intervals .

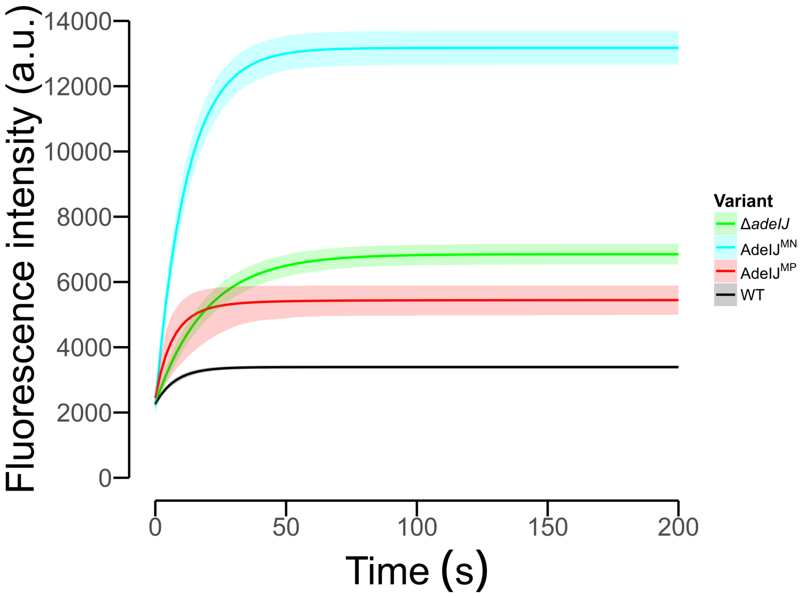
